# Structural and functional insights into a common sarbecovirus N-glycan introduced into the SARS-CoV-2 spike through a deletion

**DOI:** 10.64898/2026.12.11.773438

**Authors:** Ziqi Feng, Sabyasachi Baboo, Terrence Messmer, Monica L. Fernández-Quintero, Ding Zhang, Johannes R. Loeffler, Jolene K. Diedrich, Nandini Parlikar, Marc C. Johnson, Nicholas C. Wu, Bryan Briney, John R. Yates, Dennis R. Burton, Sandhya Bangaru, Meng Yuan, Ian A. Wilson, Andrew B. Ward

**Affiliations:** Department of Integrative Structural and Computational Biology, The Scripps Research Institute, La Jolla, CA, USA; Department of Molecular Medicine, The Scripps Research Institute, La Jolla, CA, USA; Department of Immunology and Microbiology, The Scripps Research Institute, La Jolla, CA, USA; Department of Molecular Microbiology and Immunology, University of Missouri School of Medicine, Columbia, MO, USA; Department of Biochemistry, University of Illinois Urbana-Champaign, Urbana, IL, USA; Carl R. Woese Institute for Genomic Biology, University of Illinois Urbana-Champaign, Urbana, IL, USA; Center for Biophysics and Quantitative Biology, University of Illinois Urbana-Champaign, Urbana, IL, USA; The Skaggs Institute for Chemical Biology, The Scripps Research Institute, La Jolla, CA, USA

## Abstract

N370 glycosylation is present in almost all sarbecoviruses but absent in SARS-CoV-2 due to the T372A mutation. In other sarbecoviruses, the N370 glycan favors the RBD-down conformation of the spike and reduces viral infectivity. A cryptic SARS-CoV-2 lineage, NJ, isolated from wastewater, and two other isolates independently restored the N370 glycan via an A372 deletion. Here, we investigate structural and functional effects of this deletion-introduced N370 glycan in SARS-CoV-2 and other sarbecoviruses. Cryo-EM structures and molecular dynamics simulations reveal that this N370 glycan does not lock the spike in the RBD-down conformation and forms distinct interactions with the adjacent N343 glycan. Mass spectrometry confirms that the N370 glycan is associated with altered glycoforms at the neighboring N343 site. Furthermore, functional assays indicate minimal impact of the deletion-induced N370 glycan on viral infectivity, RBD-ACE2 binding affinity, and binding to most RBD antibodies. These findings elucidate unique structural consequences of A372 deletion-mediated N370 glycosylation and provide insights into SARS-CoV-2 evolution and immune escape mechanisms.

## Introduction

Severe acute respiratory syndrome coronavirus 2 (SARS-CoV-2), the causative agent of the coronavirus disease 2019 (COVID-19) pandemic, has exerted a profound impact on global health^1^. As a member of the betacoronavirus genus, SARS-CoV-2 utilizes its trimeric spike (S) glycoprotein to mediate host cell entry by engaging the human angiotensin-converting enzyme 2 (hACE2) receptor^2^. The spike protein is extensively N-glycosylated, and these glycans contribute to protein folding, conformational dynamics, receptor engagement, immune evasion, and viral infectivity^3–5^. Thus, elucidating the structural and functional roles of spike glycans is essential for understanding viral evolution and adaptation.

SARS-CoV-2 and SARS-CoV, both members of the Sarbecovirus subgenus, utilize the receptor-binding domain (RBD) of their spike glycoproteins to engage ACE2. Their spike proteins share approximately 76% sequence identity and exhibit high structural similarity^1,6,7^. Almost all sarbecoviruses have both N343 and N370 N-glycosylation sites, but the N370 glycosylation is absent in SARS-CoV-2 due to a T372A mutation that disrupts the N-glycosylation sequon (**Supplementary Fig. 1**). In other sarbecoviruses, the N370 glycan functions as a molecular latch^8–13^. Previous cryo-EM structures of sarbecovirus spike proteins revealed that the N370 glycan interacts with hydrophobic residues on the adjacent protomer RBD, including L/Y455, L/F456, and Y489 (all aligned to SARS-CoV-2 numbering), thereby stabilizing the RBD in the “down” conformation^8–13^ (**Supplementary Fig. 2**). In these structures, the N370 and N343 glycans are spatially separated and oriented parallel to each other. Furthermore, only a few RBD crystal structures have resolved the N370 glycan due to its flexibility. Structures containing both N370 and N343 glycans show them adopting similar orientations with no observable interaction^14–16^ (**Supplementary Fig. 3a)**. Loss of the N370 glycosylation increases ACE2 binding, enhances viral infectivity and replication, and releases the spike protein from the locked all-RBD-down conformation^12,17,18^, suggesting that the T372A mutation and consequent loss of N370 glycosylation could have emerged as an evolutionary adaptation that facilitated viral emergence and global spread^18^.

We recently reported a SARS-CoV-2 cryptic lineage from wastewater, NJ, that reintroduced the N370 glycosylation site^19^ (**Supplementary Fig. 1**). The N370 glycan reintroduction was not through an A372T reversion, but an A372 deletion (A372del) that changes the ‘^370^NSAS’ motif to ‘^370^NS-S’. A372del is a short in-frame spike deletion that is essentially absent from circulating SARS-CoV-2. Among 15,611,855 genomes in GISAID (accessed October 2026), only two carried it: hCoV-19/Indonesia/RI-GS-GSILab-902961/2022 (EPI_ISL_9846700, AY.23) and hCoV-19/Russia/PRI-RII-MH143105S/2023 (EPI_ISL_18111020, AY.122; EPI_SET_261027ru).

Both arose on Delta backgrounds that retain serine at positions 371, 373 and 375, so the deletion juxtaposes N370, S371 and S373 to generate an N-X-S sequon. This configuration cannot form in Omicron, because the S373P mutation carried by BA.2 and its descendants places a proline at the third sequon position; A372del can therefore restore N370 glycosylation only on an S373 background, such as Delta or the NJ lineage.

The NJ lineage greatly diverges from SARS-CoV-2 WT and all major variants including Omicron. Its RBD contains numerous mutations and exhibits the highest hACE2 binding affinity reported among tested variants. In our previous study, we resolved high-resolution crystal structures of the NJ-RBD (PDB: 9Z1F and 9Z1G)^19^. After structural analysis, we revealed an unexpected conformational shift: the N370 glycan is rotated by more than 90° relative to the canonical orientation found in other sarbecoviruses. This rotation enables the N370 glycan to form direct interactions with the adjacent N343 glycan (**Supplementary Figs. 3a and 4a-b**). The N343 glycan is highly conserved across all sarbecoviruses and is known to act as a gate controlling spike conformational transitions^20,21^.

In this study, we employed single-particle cryo-electron microscopy (cryo-EM) to investigate structures of spike proteins carrying the N370 glycan, introduced by either the A372del (‘^370^NS-S’, similar to the NJ lineage) or an A372T mutation (‘^370^NSTS’, similar to non-SARS-CoV-2 sarbecoviruses), in both apo and hACE2-bound states. Structural analysis revealed that the A372del reintroduces the N370 glycosylation in a distinct orientation that engages with the N343 glycan, closely resembling the conformation observed in the NJ-RBD. In contrast, the N370 glycan introduced by the A372T mutation adopted a conformation similar to that of ancestral sarbecoviruses. These findings were further supported by molecular dynamics (MD) simulations. Analysis of cryo-EM particle distributions indicated that the A372T-derived N370 glycan locks the spike exclusively in the all-RBD-down state in the apo form, whereas the N370 glycan from the A372del does not fully restrict RBD mobility, permitting “up” conformations. Binding assays revealed that the N370 glycan introduced by residue 372 deletion had minimal effects on hACE2 interaction or most RBD binding antibodies, with the exception of a glycan-binding antibody. Notably, infectivity assays yielded distinct outcomes: the A372del variant retained infectivity comparable to the wild-type (WT, Wuhan-Hu-1) strain, whereas the A372T variant showed markedly reduced infectivity, consistent with prior reports. Mass spectrometry further demonstrated that the N370 glycan introduced by the A372del alters the glycoform composition of the adjacent N343 glycan, corroborating their direct glycan interactions. Together, our results uncover the structural and functional consequences of the atypical N370 glycan introduced by the A372del. This work provides new insights into glycosylation-dependent dynamic changes in the spike and offers a framework for understanding potential evolutionary trajectories of SARS-CoV-2.

## Results

### Structural basis of N370 glycan reorientation by A372del

To investigate whether the A372del drives the unique glycan conformation observed in the NJ lineage, we introduced the A372del into the SARS-CoV-2 WT spike (‘^370^NS-S’, designated WT-A372del) and generated the A372T mutant (‘^370^NSTS’, designated WT-A372T) for comparison. All of the spike proteins in our experiments contained a trimerization domain, HexaPro mutations, and a mutated S1/S2 furin cleavage site^22,23^. Both constructs yielded homogeneous trimers. To validate and visualize the presence of the N370 glycan, we determined cryo-EM structures of the SARS-CoV-2 WT, WT-A372T, and WT-A372del spikes in the apo state and in complex with hACE2 (**Fig. 1, Supplementary Figs. 5-9, and Supplementary Table 1**). Cryo-EM analysis revealed a divergence in conformational landscapes among the three spikes. As described previously^5^, we used 3D variability analysis to resolve the distinct RBD conformational states and classified all particles accordingly, so that the population of each conformation could be quantified as a fraction of the total particles. In the apo state, the WT-A372T spike existed exclusively in the all-RBD-down conformation, whereas 26% of WT-A372del and 39% of WT spike particles exhibited flexible conformations characterized by disordered RBD density (**Supplementary Table 2**). In the closed conformation structures (2.9 Å resolution for WT-A372T, 2.7 Å for WT-A372del), the N370 glycans were well resolved and seen to interact with L455, F456, Y489 and Q493 on the adjacent RBD, but did not contact the N343 glycan, consistent with prior observations^12^ (**Fig. 1a,b**). Upon incubation with hACE2, the three spikes again differed in their propensity to open, although not in the same rank order as in the apo state. All WT-A372del spike particles exhibited RBD-up, hACE2-bound conformations, compared with 67% of WT and 42% of WT-A372T spike particles (**Supplementary Table 3**). Together, these results suggest that the WT-A372T spike exists in a relatively closed conformation resulting in reduced hACE2 binding, whereas the WT-A372del spike retains partial RBD flexibility comparable to WT in the apo state and is fully engaged by hACE2.

**Fig. 1:**
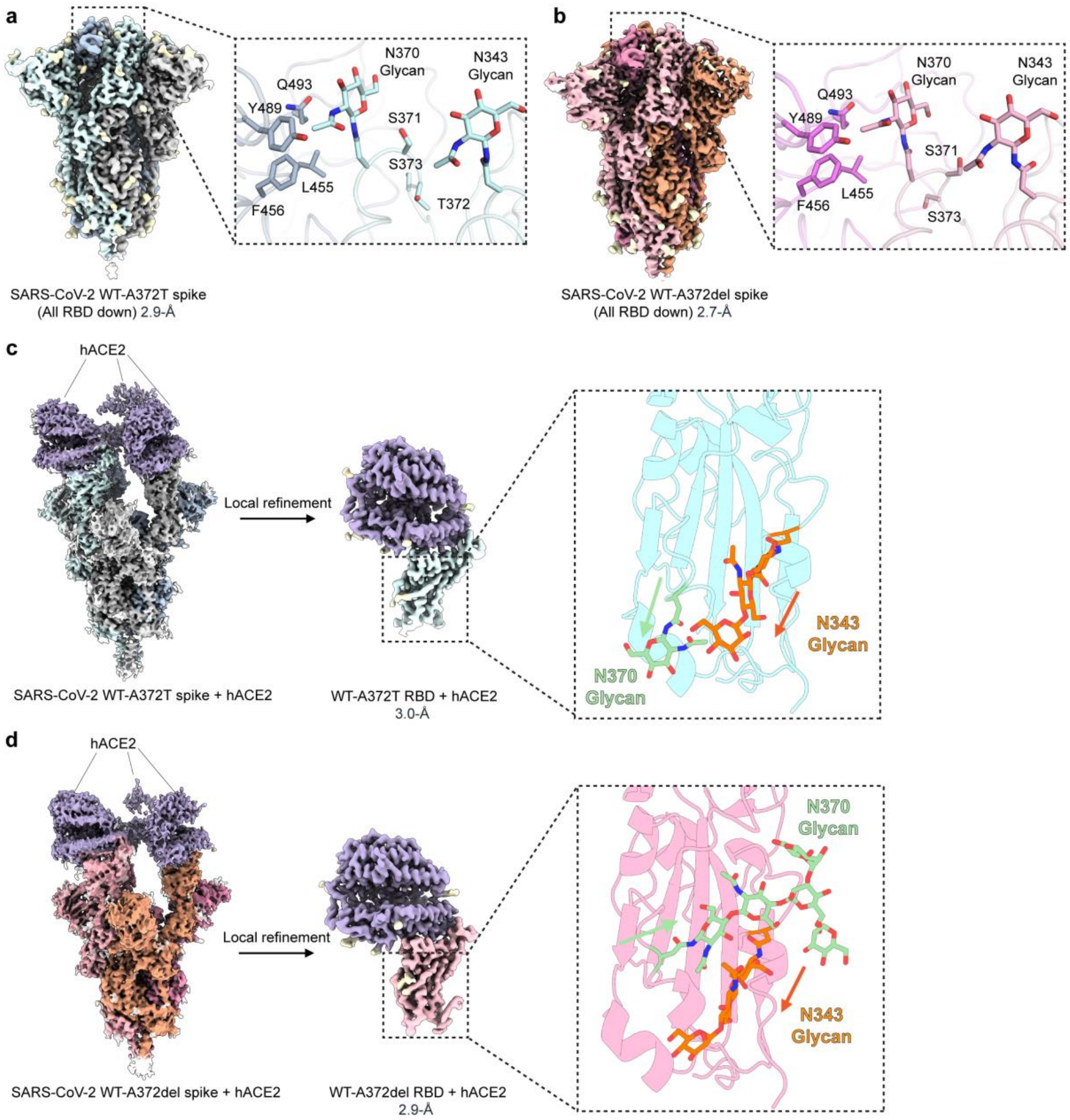
Structural overview of SARS-CoV-2 WT-A372T and WT-A372del spike proteins. **a**,**b**, Left: Cryo-EM density maps of SARS-CoV-2 WT-A372T and WT-A372del spike proteins in all-RBD-down conformation, respectively. Maps are colored by protomer: light blue, light cyan, and light gray for WT-A372T; pink, light orange, and light magenta for WT-A372del. Map resolutions are labeled. Right: Magnified views around the N370 glycan site. The N370 glycan interacts with L455, F456, Y489 and Q493 on the adjacent RBD. The N343 glycan is also shown. **c**,**d**, Left: Cryo-EM density maps of the entire WT-A372T and WT-A372del S/hACE2 complexes, respectively, with all RBDs in the up conformation and bound to hACE2. Middle: Cryo-EM density maps of the WT-A372T and WT-A372del RBD in complex with hACE2 obtained by focused local refinement, respectively. hACE2 is colored in purple, and spike protomers are colored as in panels A-B. Right: Zoomed-in view of the RBD. N343 and N370 glycans are shown and colored in orange and pale green, respectively. Glycan orientation is indicated by arrow.

The local refinement maps of the WT-A372T and WT-A372del RBDs in complex with hACE2 were resolved at 3.0 and 2.9 Å resolutions, respectively (**Fig. 1c,d**). The glycan densities at both N343 and N370 were well defined, with multiple sugar moieties resolved (**Fig. 1c,d and Supplementary Fig. 4c,d**). In both complexes, the N343 glycan adopted a similar orientation; however, the N370 glycans exhibited distinct orientations between the two structures. In WT-A372T, the orientation of N343 and N370 glycans was parallel (**Fig. 1c**), as seen in previous sarbecovirus RBDs (**Supplementary Fig. 3a**). In contrast, in WT-A372del, the glycans interacted with each other, recapitulating the NJ-RBD configuration (**Fig. 1d and Supplementary Fig. 3a**). We attribute this structural divergence to the A372del, which shifts the local loop and rotates the N370 glycan. Comparative analysis of RBD structures revealed intra-chain hydrogen bonds between the N343 and N370 glycans (**Supplementary Fig. 3b**). These H-bonds, along with interactions with nearby RBD residues, stabilized the crossed conformation in WT-A372del and NJ RBDs. In contrast, WT-A372T and other sarbecovirus RBDs lacked these interactions, consistent with the generally weaker N370 glycan density and shorter glycan branch observed in those cases (**Supplementary Fig. 4c**).

### Effect of T372A and T372 deletion in other sarbecoviruses

To investigate whether the structural effects of a mutation or deletion at position 372 on the N370 glycan are conserved in other sarbecoviruses, we introduced the T372A mutation (‘^370^NSAS’, removing N370 glycan, as in the SARS-CoV-2 WT spike) and the T372 deletion (‘^370^NS-S’, as in the NJ lineage) into the RaTG13, Pangolin_GD, and WIV1 spikes, all of which carry a ‘^370^NSTS’ motif. The Pangolin_GD and WIV1 spikes engage hACE2, whereas the RaTG13 spike does not interact efficiently with the hACE2^24^. We therefore included RaTG13 to ask whether changes at position 372 (N370 glycan) alone are sufficient to enable receptor engagement.

We first assessed the binding affinities between the spike variants and hACE2 using surface plasmon resonance (SPR) (**Fig. 2**). The three SARS-CoV-2 spikes provided an internal benchmark: WT-A372T bound hACE2 most weakly (K_D_ = 719 nM), WT bound with intermediate affinity (154 nM), and WT-A372del bound most tightly (99 nM). This rank order reproduces the proportion of receptor-engaged spike particles measured by cryo-EM (42%, 67% and 100%, respectively; **Supplementary Table 3**), supporting the use of particle distributions as a readout of receptor engagement. A somewhat similar effect was observed across the sarbecovirus panel. The Pangolin_GD WT spike showed no detectable binding to hACE2, whereas both the T372A mutation and the T372 deletion conferred measurable binding (K_D_ = 139 nM and 291 nM, respectively). The WIV1 WT spike bound weakly (2260 nM), and binding was improved by both changes (856 nM for T372A and 76 nM for T372del). The binding results indicate that the ^370^NSTS motif is the least favorable for receptor engagement, and that either removing the N370 glycan or repositioning it through the T372 deletion improves binding relative to it.

**Fig. 2:**
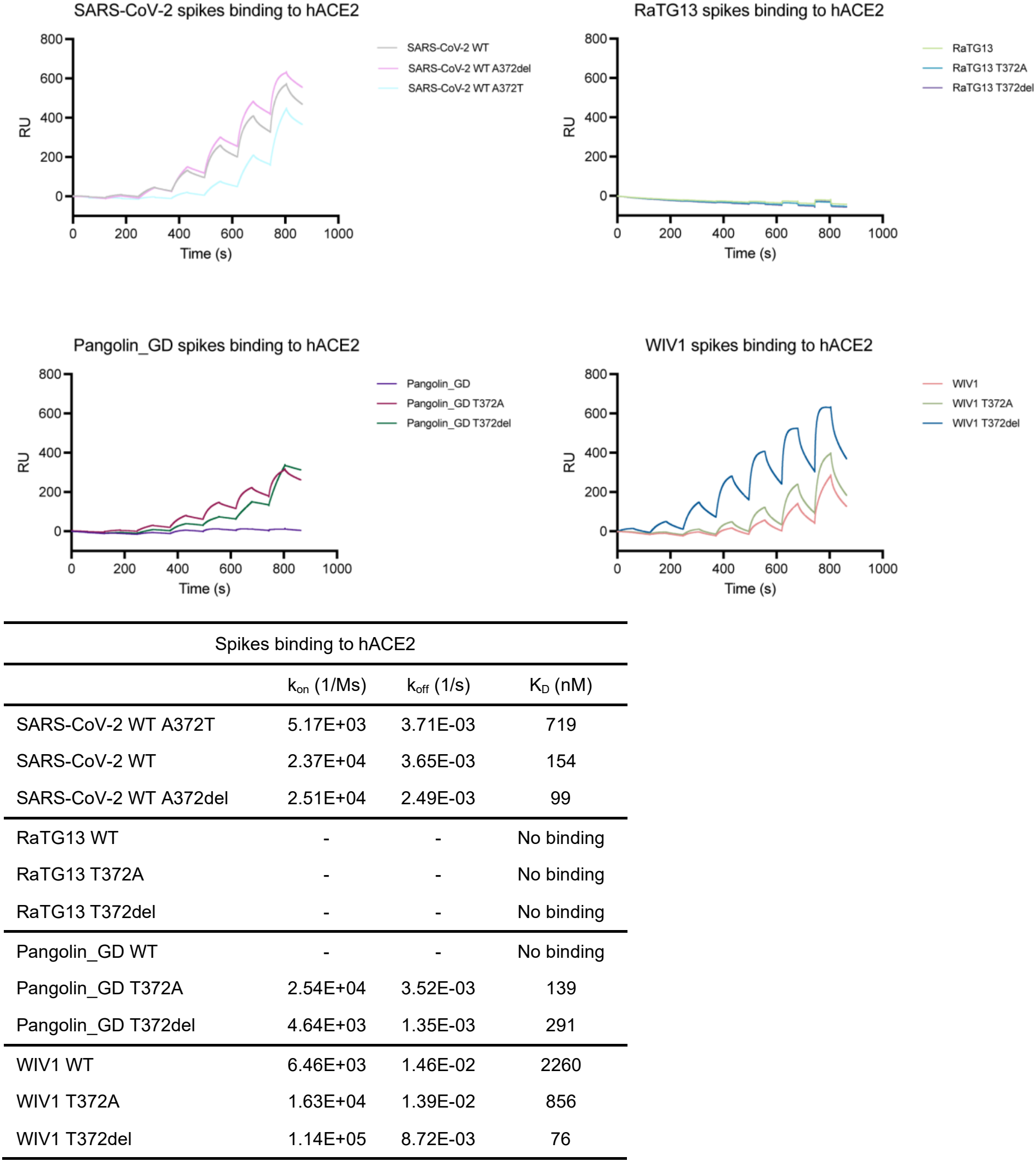
Binding kinetics and affinities of sarbecovirus spike proteins to hACE2. Top: Representative SPR sensorgrams illustrating the interaction of diverse sarbecovirus spike proteins and variants (SARS-CoV-2, RaTG13, Pangolin_GD, and WIV1) with hACE2. The colored lines show the binding responses (RU) at multiple hACE2 concentrations over time. Bottom: Summary of the kinetic and equilibrium binding parameters. The dissociation constant (K_D_) and rate constants (k_on_, k_off_) quantify the binding affinity, with corresponding units. “No binding” indicates no interactions observed at the detection limit.

Notably, these differences were carried mainly by the association rate: WIV1-T372del associated 17.6-fold faster than WIV1 WT while its dissociation rate changed only 1.7-fold, and SARS-CoV-2 WT-A372del associated 4.9-fold faster than WT-A372T with a 1.5-fold difference in k_off_; Pangolin_GD T372del was the exception, its slower association being offset by a slower dissociation rate (**Fig. 2**). A predominantly k_on_-driven effect is what would be expected if changes at position 372 act by increasing the fraction of spikes presenting an RBD in the “up” state, rather than by altering the RBD-hACE2 interface.

We subsequently determined cryo-EM structures of these same variants in both the apo state and in complex with hACE2 (**Supplementary Table 1 and Supplementary Figs. 8 and 9**). Cryo-EM analysis revealed distinct conformational landscapes among the Pangolin_GD and WIV1 spikes. In the apo state, Pangolin_GD WT and T372A spikes were classified exclusively in the all-RBD-down conformation, whereas 11% of T372del spike particles exhibited flexible conformations with disordered RBD density. Upon addition of hACE2, no WT spike particles, 8% of T372A, and 15% of T372del spike particles adopted an RBD-up conformation engaging the receptor. This trend was more pronounced in WIV1: in the apo state, no WT spike particles, but 27% of T372A and 100% of T372del spike particles displayed flexible conformations. In the hACE2-bound complexes, 30% of WIV1 WT, 47% of WIV1 T372A, and 100% of T372del spike particles showed at least one RBD in the up conformation bound to hACE2 (**Supplementary Tables 2 and 3**). Together, these spike particle distributions support the hypothesis that the T372 deletion, and to a lesser extent the T372A mutation, relieves the structural constraints on the RBD, shifting the conformational equilibrium toward “up” states that are competent for hACE2 binding.

The local refinement maps of the Pangolin_GD-T372A, Pangolin_GD-T372del, WIV1-WT, WIV1-T372A, and WIV1-T372del RBDs in complex with hACE2 were resolved at 3.2, 3.4, 3.8, 3.3, and 3.2 Å resolutions, respectively (**Fig. 3**). In all five structures, the N343 glycan adopted a conserved orientation. As expected, no glycan density was present at position 370 in the Pangolin_GD-T372A and WIV1-T372A RBDs. In ‘^370^NSTS’ RBDs such as the WIV1-WT RBD, N343 and N370 glycans were oriented parallel to each other, mirroring the configuration observed in the SARS-CoV-2 WT-A372T structure. Conversely, all ‘^370^NS-S’-containing RBDs adopted another conformation: in both Pangolin_GD-T372del and WIV1-T372del RBDs, the N343 and N370 glycans intersected and interacted with each other, recapitulating the crossed conformation observed in the SARS-CoV-2 WT-A372del and NJ RBDs.

**Fig. 3:**
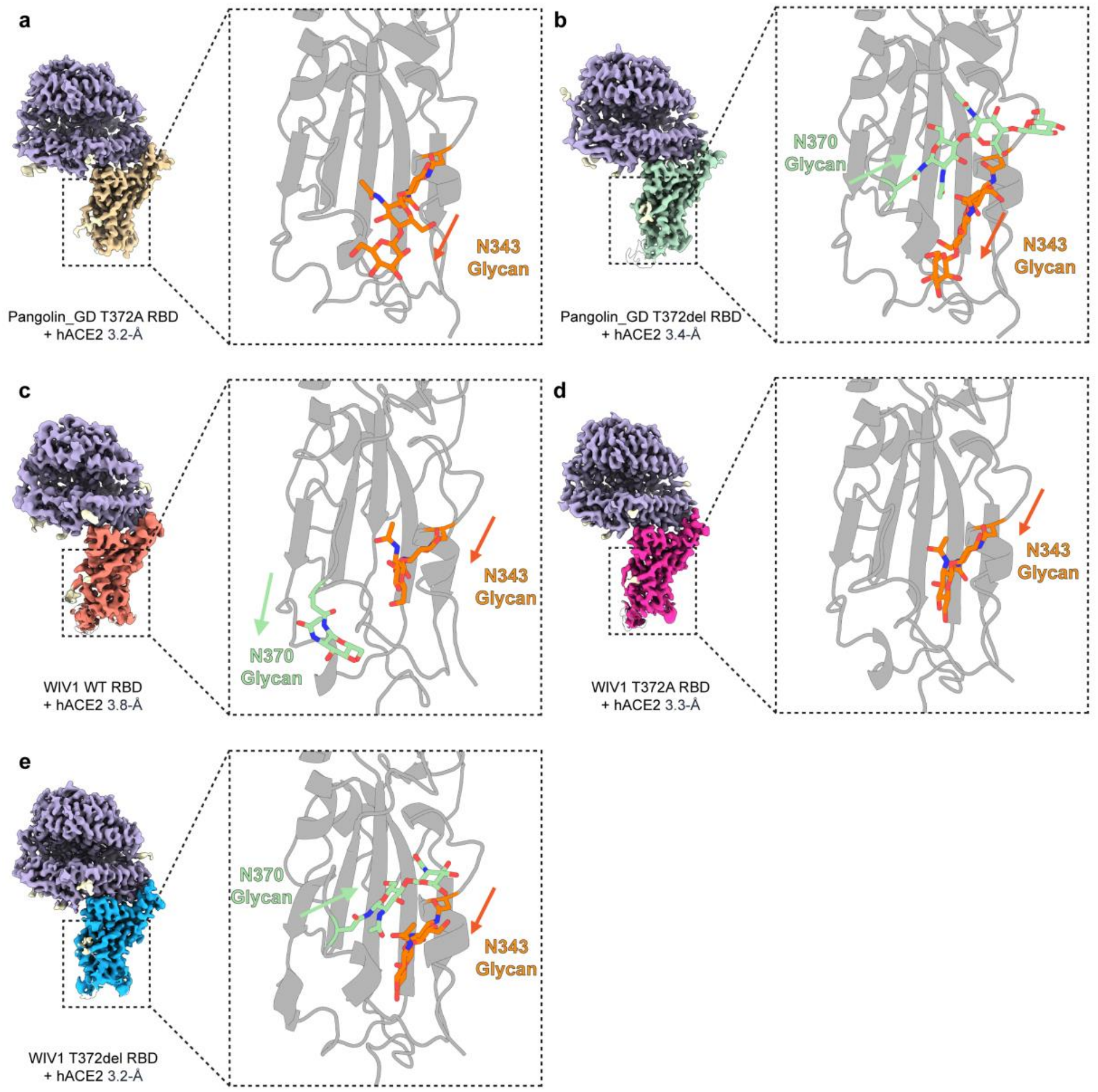
Cryo-EM structures of hACE2 in complex with diverse sarbecovirus RBDs. **a–e**, Left panels: Cryo-EM density maps of hACE2 complexed with Pangolin_GD T372A (**a**), Pangolin_GD T372del (**b**), WIV1 WT (**c**), WIV1 T372A (**d**), and WIV1 T372del (**e**) RBDs, obtained by focused local refinement (resolutions ranging from 3.2 to 3.8 Å). The hACE2 molecule is uniformly colored in purple, while each RBD is distinctively colored. Right panels: Zoomed-in ribbon models of the corresponding RBDs. RBDs are colored in gray. N343 and N370 glycans, where present, are shown as sticks and colored in orange and pale green, respectively. Arrows indicate the orientations of the glycans.

**Fig. 4:**
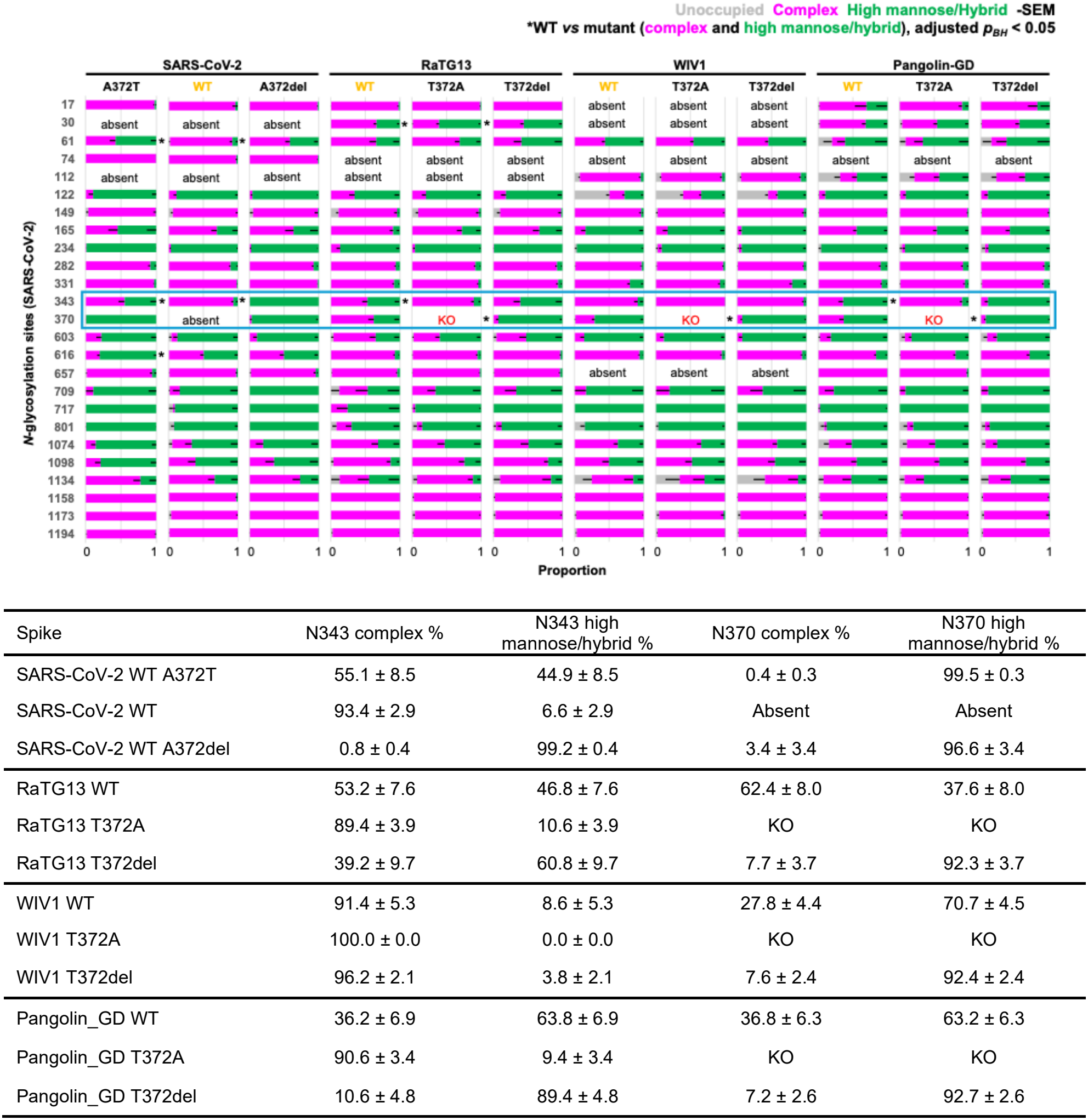
Site-specific N-glycosylation profiling of wild-type and mutant sarbecovirus spike proteins. Top: Bar graphs illustrate the quantitative differences in site-specific N-glycosylation states between wild-type and mutant spikes (SARS-CoV-2, RaTG13, WIV1, and Pangolin-GD), as determined by DeGlyPHER. The proportions of N-glycan populations at each site are color-coded: unoccupied (gray), complex (magenta), and high mannose/hybrid (green). The blue bounding box highlights structural sites N343 and N370, demonstrating that the introduction of a threonine (e.g., A372T in SARS-CoV-2) or a deletion at residue 372 (A372del or T372del) successfully results in glycosylation at N370. “KO” denotes the knockout of the N370 glycosylation motif (e.g., via T372A mutation), while “absent” indicates the natural lack of a corresponding N-glycosylation site in that specific strain. Error bars represent the mean ± SEM. Asterisks (*) denote statistically significant differences in glycan processing (complex and high mannose/hybrid proportions) between WT and the respective mutants (adjusted *p* < 0.05). Bottom: Site-specific glycoform distributions at N343 and N370 in wild-type and mutant sarbecovirus spikes.

The RaTG13 spike was a notable exception. All three RaTG13 constructs (WT, T372A, and T372del) were classified exclusively in the all-RBD-down conformation, no hACE2-bound class was observed in the complex datasets, and no binding was detectable by SPR (**Fig. 2, Supplementary Tables 2 and 3**). This behavior could be explained by the receptor-binding surface of RaTG13 rather than by its 370 motif: five of the six RBD residues critical for the SARS-CoV-2-hACE2 interface are not conserved in RaTG13^24^. In addition, the RaTG13 spike trimer is intrinsically more stable and closed than that of SARS-CoV-2^8^, which may further restrict RBD opening in this background. Changes at position 372 therefore modulate the accessibility of the RBD but do not by themselves confer compatibility with hACE2.

### N370 reorientation alters N343 glycoform processing

To characterize site-specific glycosylation profiles and investigate the potential interplay between the N343 and N370 glycans, we employed the deglycosylation-dependent glycan/proteomic heterogeneity evaluation report (DeGlyPHER) approach using mass spectrometry, which identifies the glycosylation sites and quantifies site-specific glycan heterogeneity^25^. Our results demonstrated that both the SARS-CoV-2 A372T mutation and the A372del successfully introduced the N370 glycosylation, which was fully occupied and predominantly composed of high-mannose or hybrid glycoforms (**Fig. 4**; 99.5% and 96.6% high-mannose/hybrid in A372T and A372del, respectively). Remarkably, the N370 glycan induced by the A372del also substantially altered the glycoform distribution of the adjacent N343 site, shifting it from 93.4% complex glycans in WT to 0.8% complex (99.2% high-mannose/hybrid), whereas the parallel N370 glycan introduced by A372T had an intermediate effect (55.1% complex). This shift is in line with the interactions observed between these two glycans. We postulate that the interplay between the N343 and N370 glycans restricts accessibility to host glycan-processing enzymes, sterically hindering the maturation of the N343 glycan from high-mannose to complex forms. Beyond these localized changes at N370 and N343, the global glycan profiles of both mutant spikes remained comparable to that of the SARS-CoV-2 WT spike^26^.

To investigate whether this phenomenon extends beyond SARS-CoV-2, we expanded our DeGlyPHER analysis to include other sarbecovirus spikes, specifically RaTG13, WIV1, and Pangolin-GD. For each of these viruses, we evaluated the wild-type (WT) alongside their respective T372A and T372del variants. Consistently, the T372A mutation successfully knocked out the N370 glycan, whereas the T372del mutation preserved it (**Fig. 4**). In RaTG13 and Pangolin-GD, we observed a trend similar to that of SARS-CoV-2: N343 was predominantly complex when N370 was absent (T372A), and the proportion of complex glycans decreased in the WT (parallel N370 glycan) and decreased further in the T372del variants (crossed N370 glycan), with a corresponding increase in high-mannose/hybrid species (complex glycans in T372A, WT and T372del, respectively: 89.4%, 53.2% and 39.2% in RaTG13; 90.6%, 36.2% and 10.6% in Pangolin-GD; **Fig. 4**). In contrast, N343 of WIV1 remained predominantly complex in all three spikes (91.4% in WT, ∼100% in T372A, and 96.2% in T372del; **Fig. 4**). Furthermore, across all three of these sarbecoviruses, the glycoform of the N370 site itself exhibited a similar compositional shift from the parallel to the crossed orientation, characterized by reduced complex forms and elevated high-mannose/hybrid proportions (complex glycans in WT and T372del, respectively: 62.4% and 7.7% in RaTG13, 27.8% and 7.6% in WIV1, 36.8% and 7.2% in Pangolin-GD; **Fig. 4**). Together, these concurrent shifts at both sites in RaTG13 and Pangolin-GD, as in SARS-CoV-2, provide evidence of the interplay between the N343 and N370 glycans, further suggesting that their mutual steric hindrance restricts the approach of host glycan-processing enzymes.

The N343 glycoform can also be assessed directly via structure, because the core fucose added to the proximal GlcNAc during Golgi processing is characteristic of hybrid and complex glycans^27,28^. Resolving this sugar, however, requires a well-ordered RBD. We therefore used the CV38-142 Fab, which binds a conserved epitope that includes the N343 glycan and recognizes diverse sarbecovirus RBDs, including those of SARS-CoV-2, SARS-CoV, RaTG13 and Pangolin_GD^29^. This complex allowed us to ask whether the altered N343 glycoform changes how the RBD is engaged by this class of broadly reactive antibodies.

We determined the cryo-EM structures of the SARS-CoV-2 WT-A372T and WT-A372del spikes in complex with the CV38-142 Fab (**Fig. 5a,b, Supplementary Figs. 8-9 and Supplementary Table 1**). Our cryo-EM analysis confirmed that CV38-142 binds to the RBDs of both the WT-A372T and WT-A372del spikes in the all-RBD-down conformation. Through local refinement, we resolved the maps of the WT-A372T and WT-A372del S1 regions in complex with the CV38-142 Fab variable domain at 3.4 and 3.2 Å resolutions, respectively (**Fig. 5a,b**). Superimposition of these structures with the SARS-CoV-2 WT-RBD/CV38-142 crystal structure (PDB: 7LM8) revealed a nearly identical binding mode for both the WT-A372T and WT-A372del RBDs (Cα root mean square deviations [RMSDs] of ∼0.4 Å)^29^ (**Fig. 5c**), indicating that neither the A372T mutation nor the A372del alters how CV38-142 engages the RBD.

**Fig. 5:**
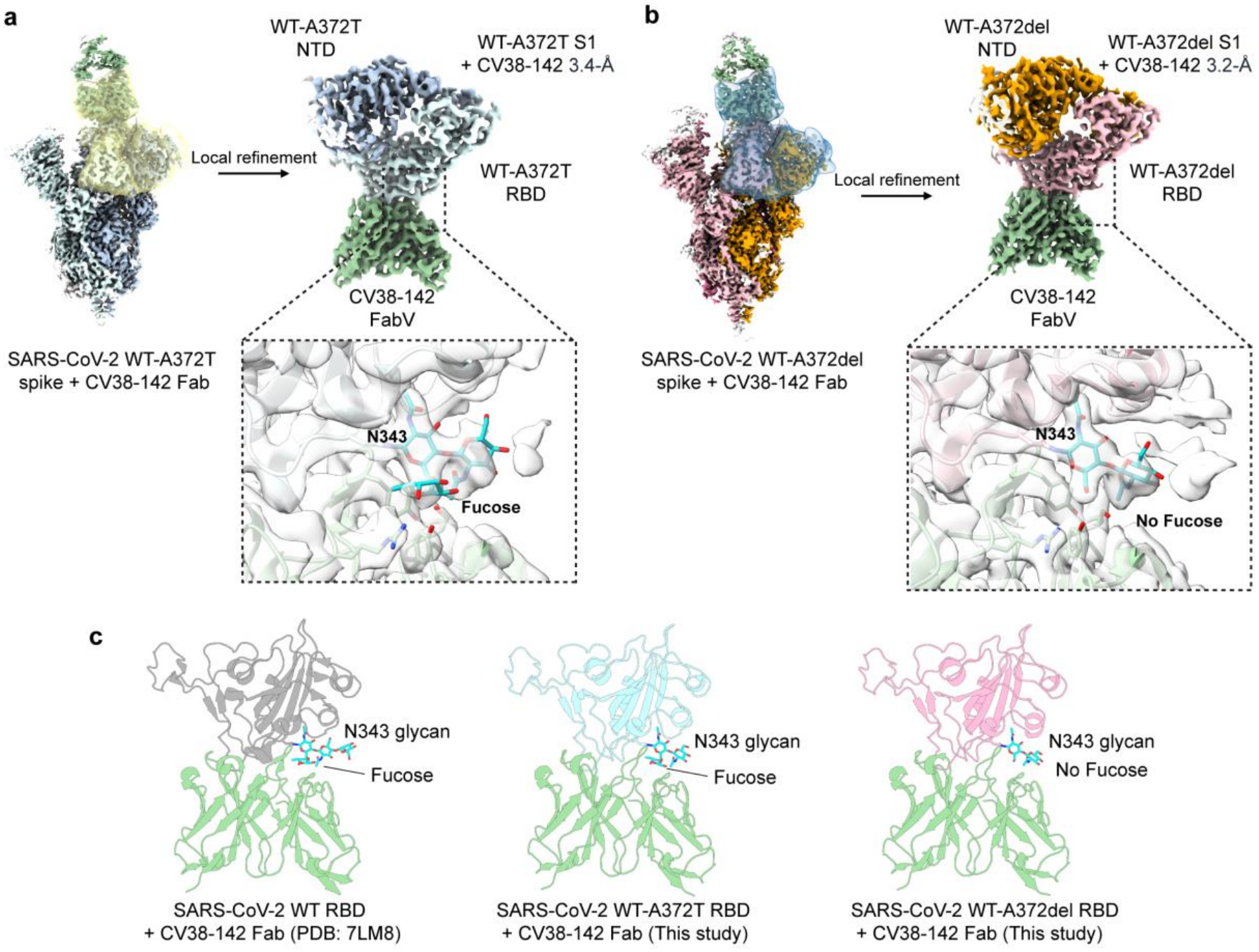
Cryo-EM structures of CV38-142 Fab in complex with SARS-CoV-2 WT-A372T and WT-A372del spike proteins. **a,b**, Left: Cryo-EM density maps of the SARS-CoV-2 WT-A372T (**a**) and WT-A372del (**b**) spike proteins complexed with CV38-142 Fab. CV38-142 Fab binds to the RBD in the “down” conformation. Fab is colored in pale green, and spike protomers are colored as in Fig. 1a**,b**. The masks used in local refinement are shown in transparent yellow and blue, respectively. Top Right: Locally refined Cryo-EM density maps focusing on the S1 subunit (RBD and NTD) and the CV38-142 Fab variable domain (FabV). The overall resolutions for the focused maps are indicated (3.4 Å and 3.2 Å, respectively). Bottom Right: Zoomed-in views of the RBD/Fab interface. Cryo-EM maps are displayed as transparent surfaces with the fitted atomic models overlaid. N343 glycans are shown as cyan sticks with clear corresponding densities. Notably, core fucosylation is present on the N343 glycan of the WT-A372T mutant (**a**) but absent in the WT-A372del mutant (**b**). **c**, Structural superimposition of SARS-CoV-2 WT RBD, WT-A372T RBD, and WT-A372del RBD in complex with CV38-142 Fab. WT RBD, WT-A372T RBD, WT-A372del RBD, and CV38-142 Fab are colored in gray, light cyan, light pink, and pale green, respectively. N343 glycans are highlighted in cyan, illustrating the presence of fucose in the WT and WT-A372T structures compared to its absence in the WT-A372del structure.

The key distinguishing feature between the two structures was the presence or absence of the cryo-EM density corresponding to the N343 core fucose. In the WT-A372T/CV38-142 complex, clear density for the N343 core fucose was resolved (**Fig. 5a**). Similar core fucose densities have been observed in previously reported crystal structures of the SARS-CoV-2 RBD (PDB: 7LM8) and SARS-CoV RBD (PDB: 7LM9)^29^. In contrast, the WT-A372del structure lacked any discernible density for the core fucose attached to the proximal N343 *N*-acetylglucosamine (GlcNAc). This difference parallels the glycoform distributions measured by mass spectrometry: core fucose was resolved at N343 only in the spike in which complex glycans predominate (55.1% complex in WT-A372T), and was absent in the spike in which N343 is almost entirely EndoH-sensitive (0.8% complex in WT-A372del; **Fig. 4**).

### MD simulation reveals stabilization of the crossed glycan topology

To further investigate the conformational landscapes and characterize the dynamic interplay between the N343 and N370 glycans, we performed molecular dynamics (MD) simulations for three RBD constructs: the NJ, SARS-CoV-2 WT-A372del, and WT-A372T RBDs. Simulations were initiated using their experimentally determined coordinates, where NJ and WT-A372del models adopted the crossed glycan topology, whereas the WT-A372T model began in the parallel arrangement. To quantitatively assess the conformational heterogeneity and relative orientations of the glycans, we performed clustering analysis on 2,000 frames from each trajectory using an RMSD cutoff of 11 Å. The WT-A372del RBD exhibited the greatest conformational rigidity, resolving into only four distinct clusters, followed by the NJ-RBD with seven clusters (**Fig. 6a,b**). We attribute the comparatively increased flexibility of the NJ-RBD (relative to WT-A372del) to the presence of additional mutations within the NJ background^19^. In contrast, the WT-A372T RBD displayed the largest number of clusters (ten), indicating maximal conformational variability and the weakest inter-glycan stabilization (**Fig. 6c**). An analysis of the cluster populations revealed that 70% of the WT-A372del RBD frames maintained the crossed conformation, compared to 30.5% for the NJ RBD and a mere 10% for the WT-A372T RBD (**Fig. 6d-i**). These dynamic profiles, in conjunction with our structural data, underscore the dominant role of the A372del in restricting glycan flexibility and promoting inter-glycan engagement.

**Fig. 6:**
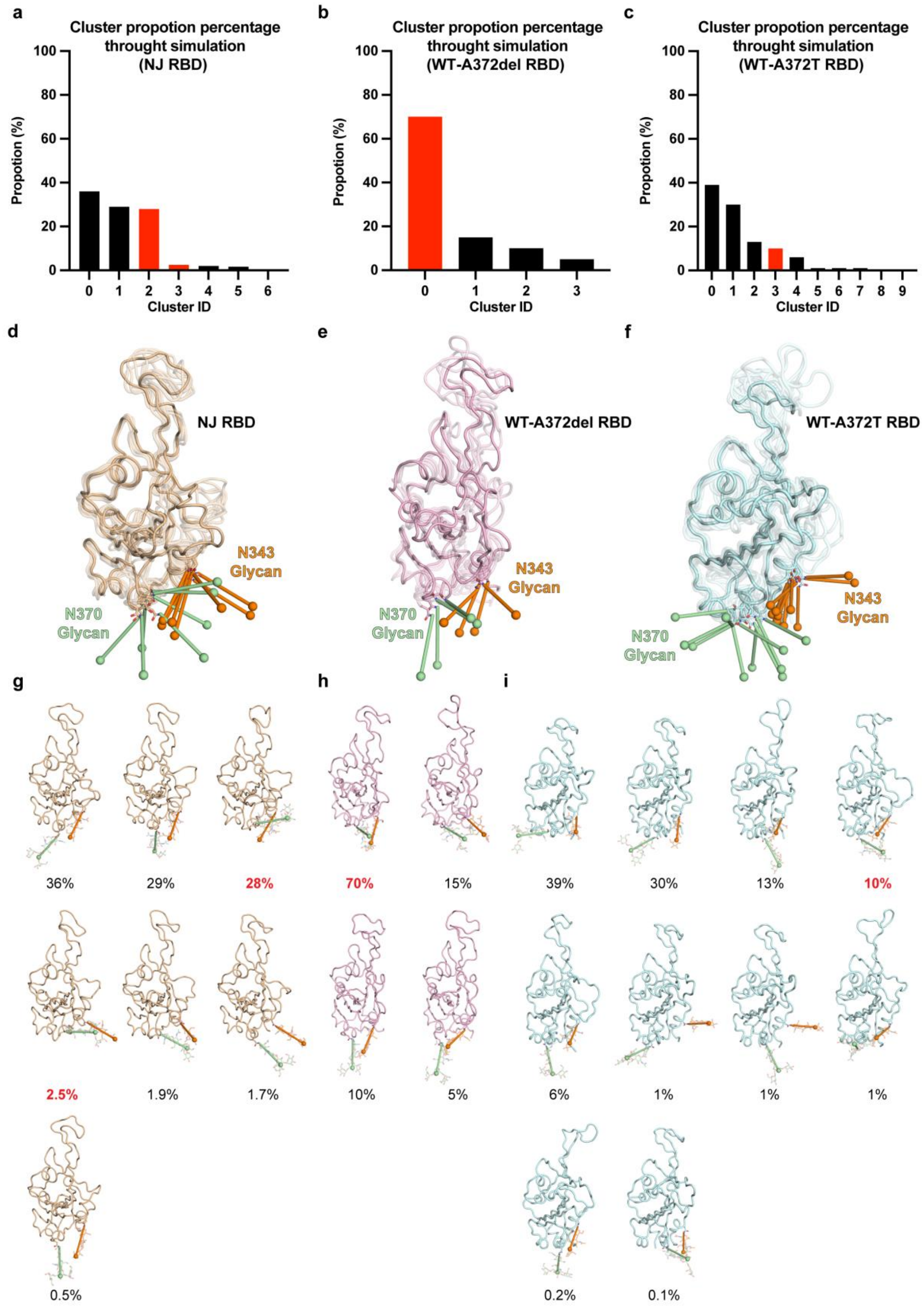
Cluster distribution and structural representatives from molecular dynamics (MD) simulations of RBD highlighting the conformational diversity/variability of the N343 and N370 glycans. **a–c**, Bar plots detailing the population proportion (%) of distinct conformational clusters identified throughout the MD simulations for the NJ RBD (a), WT-A372del RBD (b), and WT-A372T RBD (c). The X-axis represents different cluster representatives, and the Y-axis indicates the relative proportion (%) of each cluster. Red bars represent clusters in which N343 and N370 glycans adopt a “crossed” conformation. **d–f**, Structural superimpositions of all cluster representatives for the NJ (**d**), WT-A372del (**e**), and WT-A372T (**f**) RBDs, colored in wheat, light pink, and pale cyan, respectively. The core N-glycans at positions 343 and 370 are displayed as orange and pale green sticks, respectively, with terminal spheres indicating their directional projection. **g–i**, More detailed views of individual clusters for NJ RBD (**g**), WT-A372del RBD (**h**), and WT-A372T RBD (**i**), respectively. The color scheme is same as the panel **d–f**. The percentage shown below each structure corresponds to the proportion of each cluster in the trajectory. Percentages highlighted in red directly correspond to the red bars in panels **a–c**, indicating the specific structural clusters where the N343 and N370 glycans cross.

To quantify the strength of these inter-glycan interactions, we calculated the pairwise interaction energies between the N343 and N370 glycans across the three RBDs. Our analysis revealed that both electrostatic and van der Waals interactions contribute to the stabilization of the crossed glycan architecture in the WT-A372del and NJ RBDs, resulting in a substantially more stable complex than that observed for the parallel WT-A372T configuration (**Supplementary Fig. 10a**). In addition to the glycan-glycan interactions, glycans are further tethered via direct contacts with the RBD surface, mediated by hydrogen bonds and hydrophobic interactions. Analysis of these contacts demonstrated that both the spatial distribution and the occupancy of the RBD-glycan interactions were highly conserved between the NJ and WT-A372del RBDs (**Supplementary Fig. 10b-d**). Conversely, the WT-A372T variant exhibited a markedly divergent interaction network (**Supplementary Fig. 10b,e**). Together, these computational findings corroborate the critical role of the A372del in dictating the orientational preference and structural stabilization of these key glycans.

### Impact of N370 glycosylation on hACE2 and antibody binding

Receptor engagement by the trimeric spikes was measured in a context in which changes at position 372 also shift the RBD up/down equilibrium, so those experiments could not distinguish an effect on RBD accessibility from an effect on the RBD-hACE2 interface itself. We therefore turned to isolated RBDs, in which the receptor-binding surface is constitutively exposed, and measured their binding to hACE2 and to a diverse set of neutralizing antibodies. This panel comprised the parental WT and NJ RBDs together with WT-derived variants (WT-A372T and WT-A372del) and in which the residue missing at position 372 was restored by insertion of an alanine (NJ-ins372A [^370^NSAS] or a threonine NJ-ins372T [^370^NSTS]). Surface plasmon resonance (SPR) assays revealed that neither deletion- nor mutation-mediated glycosylation at the N370 site substantially altered the hACE2 binding affinity of the RBDs, with negligible effects on both association and dissociation rates (**Fig. 7a and Supplementary Fig. 11**). The N370 glycan therefore does not alter the intrinsic affinity of the RBD for hACE2, indicating that the differences measured for the trimeric spikes arise from the conformational equilibrium rather than from the receptor-binding interface, consistent with the predominantly k_on_-driven differences observed in the spike SPR measurements. Structural superimposition revealed that both the N343 and N370 glycans are situated distal to the receptor-binding motif (RBM), thereby precluding steric interference with receptor engagement.

**Fig. 7:**
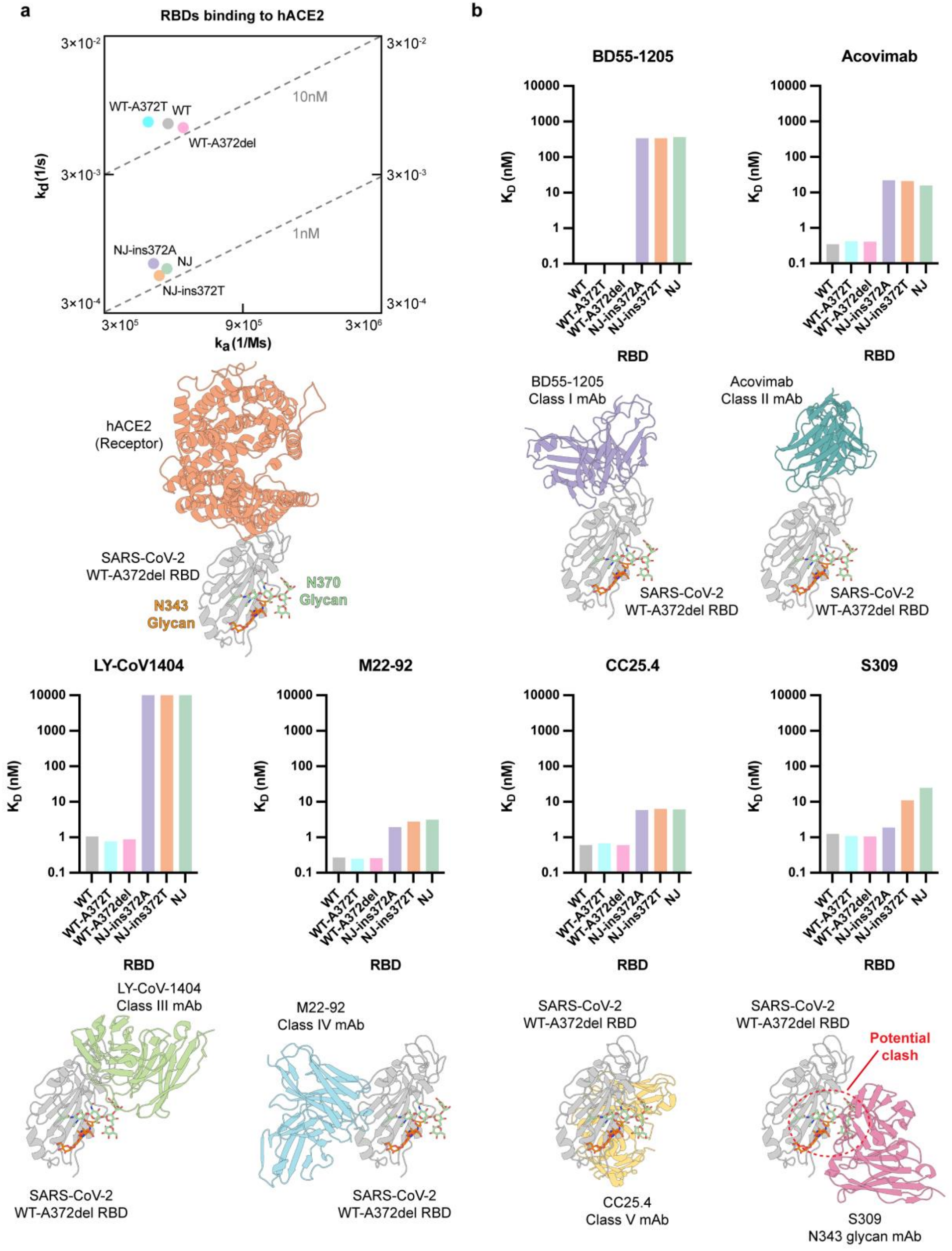
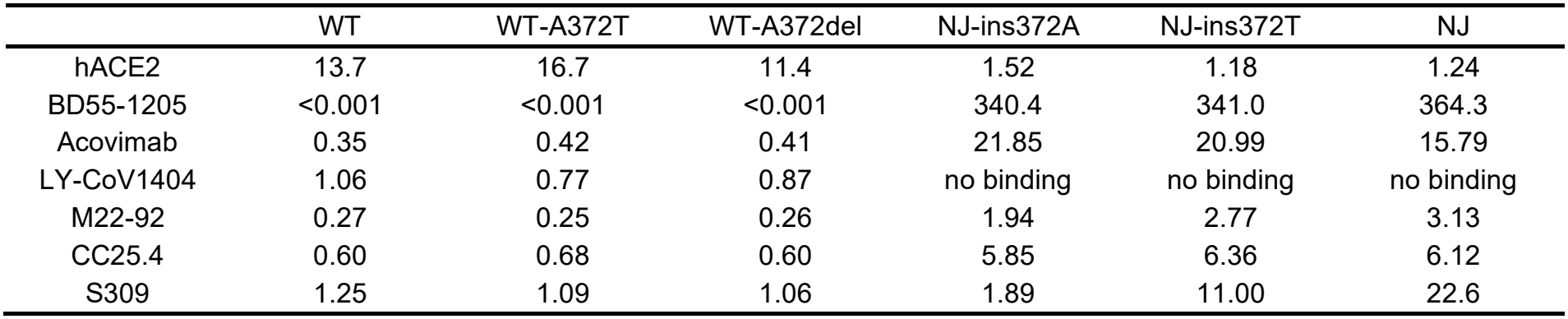
Binding affinities and structural analyses of RBD variants with hACE2 and antibodies. **a**, Top: Summary of binding affinity between RBD mutants and hACE2 using SPR. Binding affinity is expressed as the nanomolar dissociation constant (K_D_) and plotted with k_a_ (1/Ms) and k_d_ (1/s) as X- and Y-axis, respectively. The gray dashed lines labeled 1 nM and 10 nM represent K_D_ of 1 nM and 10 nM, respectively. Bottom: Structure model of the WT-A372del RBD with hACE2. The WT-A372del RBD is shown in light gray, with N343 and N370 glycans highlighted in orange and pale green, respectively. The hACE2 is colored in light orange. **b**, Top panels: Bar graphs displaying the binding affinities (K_D_, in nM) of the RBD mutants to six antibodies (BD55-1205, Acovimab, M22-92, LY-CoV1404, CC25.4, and S309), measured using BLI. Different RBD mutants are represented as color-coded columns on the X-axis. The Y-axis shows the binding affinity expressed as the nanomolar dissociation constant (K_D_) in the logarithmic scale. Bottom panels: Structural superimpositions of the WT-A372del RBD (light gray) with the respective antibodies (distinctly colored) representing different epitope classes (Classes I–V and N343 glycan-targeting). Structural alignment reveals no apparent steric clashes between the WT-A372del RBD and Class I–V antibodies. However, a potential steric clash (indicated by the red dashed circle) is observed between the introduced N370 glycan and the S309 antibody. Source values for all affinities (K_D_, in nM) shown in (**a**) and (**b**) are provided in Table below.

We next evaluated binding to five representative neutralizing antibodies spanning distinct structural classes: BD55-1205 (Class I), Acovimab (Class II), LY-CoV1404 (Class III), M22-92 (Class IV), and CC25.4 (Class V)^30–34^. Among these, BD55-1205, M22-92, and CC25.4 are characterized as broadly neutralizing antibodies capable of recognizing most VOCs and VOIs. Biolayer interferometry (BLI) binding assays demonstrated that the introduction of the N370 glycosylation had minimal impact on antibody binding across all evaluated WT- and NJ-derived RBD variants (**Fig. 7b and Supplementary Fig. 11**). Structural superposition confirmed that the N370 glycan does not sterically overlap with the defined epitopes of these antibodies, in agreement with the BLI binding data (**Fig. 7b**). Notably, the NJ-derived RBDs exhibited lower antibody binding across all classes, including complete loss of LY-CoV1404 binding, relative to the WT-derived RBDs. We attribute this reduction to the accumulation of numerous unique mutations, in agreement with previous reports^19^.

Finally, given the observed interaction between the N343 and N370 glycans, we assessed binding to S309, a neutralizing antibody that targets a conserved epitope encompassing the N343 glycan^35^. S309 engaged all WT-derived RBDs with comparable affinities. In contrast, within the NJ background, the presence of the N370 glycan (NJ and NJ-ins372T) substantially reduced S309 binding affinity compared to the non-glycosylated variant (NJ-ins372A) (**Fig. 7b and Supplementary Fig. 11**). Importantly, the non-glycosylated NJ-ins372A variant inherently exhibited weaker affinity than the WT RBD, indicating that NJ-specific mutations intrinsically compromise the S309 epitope or unfavorably alter its approach angle. We postulate that due to this pre-existing, suboptimal binding geometry, the NJ RBD-S309 interface possesses a lower tolerance for additional steric hindrance. The N370 glycan is therefore deleterious to S309 binding in the NJ background but is tolerated in the WT background, although the structural basis for this difference remains to be determined.

### Distinct viral infectivity profiles of N370 glycosylated variants

To assess the impact of these glycan modifications on viral entry, we performed infectivity assays using pseudoviruses displaying the SARS-CoV-2 WT, WT-A372del, and WT-A372T spikes, with inputs normalized by p24 content, and evaluated their infection efficiency in hACE2-expressing HeLa cells. Across all tested pseudovirus titer dilutions (neat, 5-fold, and 25-fold dilutions), the WT-A372T pseudovirus exhibited an approximately three-fold reduction in infectivity compared to the WT. This attenuation aligns with the “locked” all-RBD-down conformation observed in our cryo-EM structures and is consistent with previous reports^12^ (**Fig. 8**). In contrast, the WT-A372del pseudovirus retained an entry efficiency comparable to that of the WT (**Fig. 8**), indicating that the N370 glycosylation introduced via the A372del does not compromise viral entry capabilities. Collectively, these findings demonstrate that although the N370 glycan does not itself alter the intrinsic affinity of the RBD for hACE2, its orientation within the trimer determines how readily the spike opens, and thereby receptor engagement and viral entry: the “parallel” glycan of WT-A372T attenuated infectivity approximately 3-fold relative to WT, whereas the “crossed” glycan of WT-A372del did not.

**Fig. 8:**
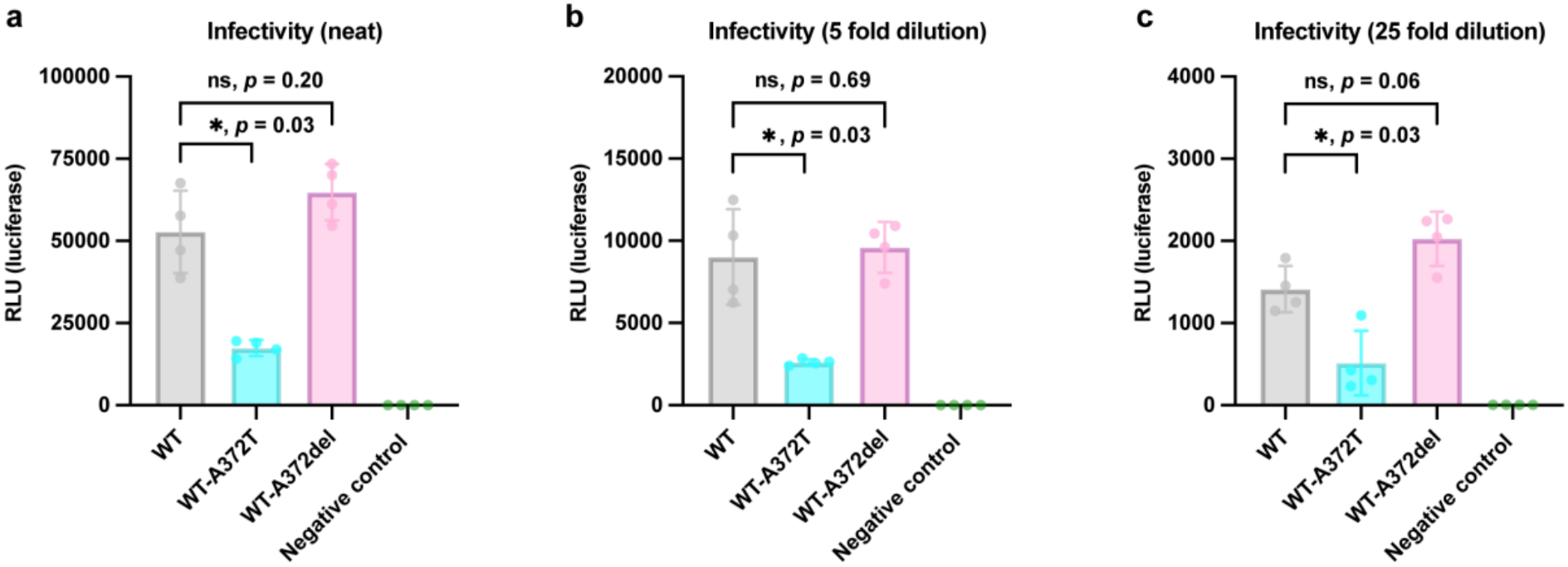
Effect of the N370 glycan on SARS-CoV-2 pseudovirus infectivity. **a–c**, Pseudovirus entry assays measuring the infectivity of SARS-CoV-2 wild-type (WT), WT-A372T, and WT-A372del variants in hACE2-expressing HeLa cells at neat (**a**), 5-fold (**b**), and 25-fold (**c**) dilutions. Pseudovirus inputs were normalized by p24 content. Infectivity is quantified by luciferase activity (relative light units, RLU). Cells incubated without pseudovirus served as the negative control. Each symbol represents one well; the four values per group are duplicate wells on each of two plates seeded at 1 × 10^5^ and 2 × 10^5^ cells per mL, and therefore represent technical replicates of a single pseudovirus preparation. Bars show mean ± s.d. Comparisons with WT were made by two-tailed Mann-Whitney tests and exact P values are shown above the brackets (ns, not significant). Because these are technical rather than independent biological

## Discussion

The evolutionary trajectory of SARS-CoV-2 seems to have been profoundly shaped by the loss of the N370 glycan, an important adaptive change from other sarbecoviruses that released RBD to enhance receptor engagement. However, the NJ cryptic lineage employs a counterintuitive evolutionary strategy, restoring this glycan through an A372del rather than a mutational reversion. Our findings demonstrate that this deletion-driven modification does not merely recapitulate the ancestral structure. Instead, it reorients the conformation of the N370 glycan and establishes a unique “crossed” glycan network with the adjacent N343 glycan. This specific structural orientation allows the reintroduction of the N370 glycan without locking the spike protein into the all-RBD-down conformation. Our structures indicate how this is achieved. In the closed spike, the N370 glycans of the WT-A372T and WT-A372del spikes are indistinguishable, both adopting the parallel arrangement with the N343 glycan. The crossed topology was observed only in the RBD-up protomers of the hACE2-bound complexes. The A372del therefore appears to act not by destabilizing the closed state, which is shared by both spikes, but by stabilizing the open one through formation of the crossed arrangement with the N343 glycan, which in our simulations is the more rigid of the two arrangements and the one with more extensive glycan-glycan contacts. On this basis, the three 370 motifs fall on a single scale. The ancestral ^370^NSAS motif carries no N370 glycan and stabilizes neither state. The ^370^NSTS motif presents the glycan in the parallel arrangement in both states, where it contacts the adjacent protomer in the closed spike and favors the all-RBD-down conformation. The ^370^NS-S motif shares this closed-state contact but additionally forms the crossed pair once an RBD rises, offsetting that stabilization. This model predicts that receptor engagement should rank ^370^NS-S > ^370^NSAS > ^370^NSTS, which is what we observed: 100%, 67% and 42% of spike particles in receptor-engaged conformations and hACE2 affinities of 99, 154 and 719 nM for the WT-A372del, WT and WT-A372T spikes, respectively. These observations highlight the remarkable structural plasticity of the spike protein and reveal a mechanism by which SARS-CoV-2 can acquire and tolerate previously unexplored glycosylation states.

In addition to altering structure conformations, the A372del also affects the maturation of the adjacent N343 glycan. Our findings suggest that the deletion-induced “crossed” conformation creates steric hindrance, potentially restricting access to host glycan processing enzymes (such as α-mannosidases and glycosyltransferases), and subsequently trapping the N343 glycan in an underprocessed, high-mannose state. The emergence of this high-mannose cluster (comprising both N370 and N343) may be both advantageous and costly for the virus. On one hand, this exposed mannose patch could enhance interactions with host C-type lectin receptors (e.g., DC-SIGN or L-SIGN), thereby facilitating lectin-mediated attachment and trans-infection, and potentially ACE2-independent entry^36–38^. On the other, it is also recognized by soluble innate immune lectins: mannose-binding lectin binds the SARS-CoV-2 spike, activates the lectin pathway of complement, and displays antiviral activity^39^.

The re-acquisition of the N370 glycan within the NJ cryptic lineage reflects a complex evolutionary strategy to reshape the SARS-CoV-2 fitness landscape. While the initial loss of N370 was a prerequisite for achieving high infectivity in the lungs and respiratory tract, its recurrence in the cryptic lineage suggests that this glycan confers a distinct selective advantage outside that setting, most plausibly during prolonged infection of a single host, where sustained immune pressure rather than efficient transmission is the dominant selective pressure. We propose that the deletion-induced “crossed” glycan conformation plays a role in structural stabilization. Our MD simulations confirm that this conformation is stabilized by extensive glycan-glycan and glycan-RBD interactions. Such structural robustness would be particularly advantageous for viral persistence in harsh extracellular environments, such as the gastrointestinal tract, and for long-term survival within chronic hosts. Consistent with an origin in prolonged infection, the only two natural occurrences of A372del that we identified in GISAID arose on Delta backgrounds, and the more recent of these (AY.122, collected in July 2023, long after Delta had been displaced) carries RBD mutations associated with Omicron-era immune escape (S477N, E484Q, and N501T). Such a combination of an archaic backbone with convergent escape mutations is characteristic of prolonged infection within a single host, the setting from which cryptic lineages such as NJ are thought to arise. Prolonged shedding from the gastrointestinal tract would also account for the recovery of such lineages from wastewater.

Collectively, the A372del enables the virus to bypass the classical fitness cost associated with the canonical N370 glycan (where infectivity is sacrificed for stability) and reach a novel evolutionary optimum where structural robustness and receptor accessibility simultaneously coexist. This route is, however, not available to currently circulating viruses: the S373P mutation carried by Omicron lineages places a proline at the third position of the prospective sequon, so deletion of residue 372 cannot restore N370 glycosylation in these backgrounds unless position 373 also changes.

## Methods

### Expression and purification of human ACE2

For cryo-EM experiments, human ACE2 (residues 19-615, GenBank: BAJ21180.1) was flanked with an N-terminal signal peptide and a C-terminal His_6_ tag and codon optimized in phCMV3 expression vector. Expi293S cells (Thermo Fisher Scientific) were then transfected with ExpiFectamine 293 reagent and incubated according to manufacturer’s instruction. Supernatants were harvested and proteins were purified by Ni Sepharose excel resin (Cytiva), eluted with 300 mM imidazole. For SPR binding experiment, human ACE2 constructs were fused with a human IgG1 Fc domain. Expi293F cells (Thermo Fisher Scientific) were transfected with ExpiFectamine 293 and incubated according to the manufacturer’s instructions. Supernatants were harvested and ACE2-Fc proteins were purified with a HiTrap Protein A HP column (Cytiva) and eluted with 50 mM sodium acetate (pH = 3.5). Protein samples were further purified with size exclusion chromatography (SEC) and buffer exchanged into 20 mM Tris-HCl, 150 mM NaCl, pH 7.4.

### Expression and purification of Fab proteins

The heavy and light chains of the Fabs (BD55-1205, Acovimab, M22-92, LY-CoV1404, CC25.4, S309, and CV38-142) were cloned into the phCMV3 vector. The plasmids were transiently co-transfected into ExpiCHO cells at a ratio of 2:1 (heavy chain to light chain) using ExpiFectamine CHO Reagent (Thermo Fisher Scientific) according to the manufacturer’s instructions. The supernatant was collected at 7 days post-transfection. The Fab was purified with a CaptureSelect CH1-XL Pre-packed Column (Thermo Fisher Scientific), followed by SEC and buffer exchanged into 20 mM Tris-HCl, 150 mM NaCl, pH 7.4.

### Recombinant full-length SARS-CoV-2 prefusion spike protein and mutants

All spike ectodomain constructs contain a C-terminal T4 fibritin trimerization domain^23^ and a Twin-strep-tag for purification. For the SARS-CoV-2 spike, we synthesized a base construct (HP-GSAS) with residues 1 to 1208 from the Wuhan-Hu-1 (WT) strain (GenBank: QHD43416.1) with six stabilizing proline (HexaPro or S6P) mutations at positions 817, 892, 899, 942, 986, and 987, trimerization domain, and the S1/S2 furin cleavage site modified to 682-GSAS-685^22,23^. WT-A372T and WT-A372del spike proteins were generated by site-directed mutagenesis. The RaTG13, Pangolin_GD, and WIV1 spike ectodomains were cloned and expressed as described above for SARS-CoV-2, and the T372A and T372del variants were generated by site-directed mutagenesis^8–10^.

### Expression and purification of recombinant spike proteins

For protein expression, Expi293F cells (Thermo Fisher Scientific: A14527, RRID: CVCL_D615) were transfected with the spike plasmid of interest. Transfected cells were incubated at 37 °C with shaking at 110 r.p.m. for 6 days for protein expression. The spike proteins were purified from the supernatants with Strep-Tactin^®^XT 4Flow^®^ high capacity (IBA Lifescience GmbH: 2-5010-025) and buffer-exchanged to TBS (20 mM tris and 150 mM NaCl, pH 7.4) before further purification with SEC. Protein fractions corresponding to the trimeric spike proteins were collected and concentrated.

### Expression and purification of RBD proteins and mutants

The receptor-binding domains (RBDs) (residues 333-528) of the SARS-CoV-2 spike (S) protein (GenBank: QHD43416.1) and the NJ RBD were cloned into a customized pFastBac vector. WT-A372del, WT-A372T, NJ-ins372A, and NJ-ins372T RBD proteins were generated by site-directed mutagenesis. The RBD constructs were fused with an N-terminal gp67 signal peptide and a C-terminal His_6_ tag. Recombinant bacmid DNA was generated using the Bac-to-Bac system (Thermo Fisher Scientific). Baculovirus was generated by transfecting purified bacmid DNA into Sf9 cells using FuGENE HD (Promega), and subsequently used to infect suspension cultures of Sf9 cells at an MOI of 5 to 10. Infected Sf9 cells were incubated at 28 °C with shaking at 110 r.p.m. for 72 h for protein expression. The supernatant was then concentrated using a 10 kDa MW cutoff Centramate cassette (Pall Corporation). The RBD proteins were purified by Ni-NTA, followed by size exclusion chromatography, and buffer exchanged into 20 mM Tris-HCl pH 7.4 and 150 mM NaCl.

### Surface plasmon resonance (SPR) binding assays

SPR measurements were conducted on Biacore S200 instrument (Cytiva Inc.). TBST (TBS with 0.005% Tween-20) buffer was used as running buffer and to reconstitute all proteins.

For spike-hACE2 binding, spike proteins were captured through their Twin-Strep-tag on the chip (Series S Sensor Chip SA) at 10 μL/min for 120 s, a flow cell without captured spike served as the reference. Monomeric hACE2 was injected as the analyte by single-cycle kinetics at 4.1, 12.3, 37, 111.1, 333.3, 1,000, and 3,000 nM (30 μL/min, 25 °C), with a 60 s association and a 60 s dissociation for each injection. The surface was regenerated between cycles. Sensorgrams were reference-subtracted and fitted to a 1:1 binding model using the Biacore S200 evaluation software to obtain apparent kinetic constants. “No binding” denotes no detectable response at 3,000 nM hACE2.

For RBD-hACE2 binding, Fc-tagged hACE2 was captured on the chip (Cytiva Sensor Chip Protein A). The capture level was targeted to 2,500 RU (response unit). A blank flow cell was treated in parallel without hACE2 injection. After immobilization, multicycle kinetic measurements were conducted on each recombinant RBD analyte. 300 nM, 100 nM, 33.3 nM, 11.1 nM, 3.7 nM, and 0 nM analyte were injected at 30 μL/min for 120 s and followed by 240 s dissociation. After each cycle, 2 steps of 30 s regeneration with 10 mM glycine buffer (pH 1.7) were used to achieve a flat baseline signal. Final SPR sensorgrams were collected by reference channel subtraction and zero concentration subtraction. The resulting data were fitted to a 1:1 binding model using the Biacore evaluation software.

### Biolayer interferometry (BLI) binding assays

Binding assays were performed by BLI using an Octet Red instrument (FortéBio). Fab proteins at 20 μg/mL in 1× kinetics buffer (1× PBS, pH 7.4, 0.01% BSA and 0.002% Tween 20) were loaded onto FAB2G sensors, and then incubated with 3.7, 11.1, 33.3, 100, and 300 nM of RBD proteins. The assay consisted of five steps: 1) baseline: 60 s with 1× kinetics buffer; 2) loading: 180 s with Fab proteins; 3) baseline: 90 s with 1× kinetics buffer; 4) association: 180 s with RBDs; and 5) dissociation: 180 s with 1× kinetics buffer. For estimating the K_D_ values, a 1:1 binding model was used.

### Cryo-EM sample preparation

For WT-A372T and WT-A372del, 3 µL of spike protein in TBS (20 mM Tris and 150 mM NaCl, pH 7.4) at 0.7 mg/mL was mixed with 0.5 µL of 0.035 mM lauryl maltose neopentyl glycol (LMNG) solution immediately before sample deposition onto an UltrAuFoil 1.2/1.3 (Au, 300-mesh; Quantifoil Micro Tools GmbH) grid that had been plasma cleaned for 25 seconds using a PELCO easiGlow™ Glow Discharge Cleaning System (Ted Pella Inc.). Following sample application, grids were blotted before being vitrified in liquid ethane using a Vitrobot Mark IV (Thermo Fisher). WT-A372T and WT-A372del had 3- and 3.5-seconds blot time, respectively. The WT-A372T and WT-A372del spike proteins were incubated with a 3-fold molar excess of hACE2 or CV38-142 Fab (protomer: hACE2/Fab = 1:1, final concentration of 0.75 mg/mL) for 30 min and following the same procedure as for the apo samples with 3 seconds blot time. The grids with glassy ice were stored in liquid nitrogen before data collection.

### Cryo-EM data collection and processing

Data collection was performed on a Thermo Fisher Glacios operating at 200 keV mounted with a Thermo Fisher Falcon 4 direct electron detector using the Thermo Fisher EPU 2 software at a magnification of 190,000x, resulting in a 0.718 Å pixel size. All micrographs were collected at a total cumulative dose of 45 e^-^/Å^2^. CryoSPARC Live Patch Motion Correction was used for alignment and dose weighting of movies. CTF estimations, particle picking, particle extraction, iterative rounds of 2D classification, ab initio reconstruction, heterogeneous refinement, homogeneous refinement, 3D Variability, global CTF refinement, and non-uniform refinement were performed on CryoSPARC^40^.

### Model building and refinement

Initial model building was performed manually in Coot using SARS-CoV-2 WT spike (PDB: 6XR8), SARS-CoV-2 WT RBD/hACE2 complex (PDB: 6M0J), and SARS-CoV-2 WT RBD/CV38-142 Fab complex (PDB: 7LM8) as the templates^6,13,29^. The models were then subjected to iterative rounds of Rosetta relaxed refinement, Phenix real space refinement, and Coot manual refinement to generate the final models^41–43^. EMRinger and MolProbity were run following each round of Rosetta refinement to evaluate and choose the best refined models^44,45^. Final map and model statistics are summarized in **Supplementary Table 1**. Figures were generated using PyMOL, UCSF Chimera, and UCSF ChimeraX^46,47^.

### Pseudovirus production

Lentivirus-based pseudoviruses were generated by transfecting HEK293T cells seeded in 10-cm dishes at ∼80% confluency. HEK293T cells were co-transfected with 2.5 µg SARS-CoV-2 D18 spike expression plasmid or spike mutants (Addgene #170442), 7.5 µg pCMV-DR8.2 packaging plasmid (Addgene #12263), and pBOBI-FLuc reporter plasmid (Addgene #170674) using Fugene 6 (Promega, E2691) according to the manufacturer’s instructions. HEK293T cells were maintained in high-glucose DMEM supplemented with 10% FBS, L-glutamine, and penicillin–streptomycin and cultured at 37 °C with 5% CO_2_. Immediately prior to transfection, the medium was replaced with Opti-MEM (Thermo Fisher Scientific, 31985062) and following transfection cells were incubated at 32 °C with 5% CO_2_. Supernatants were harvested 48 h post-transfection, clarified by 0.45 µm filtration, and stored at −80°C.

### p24 quantification

Lentivirus p24 levels were quantified using the Lenti-X™ p24 Rapid Titer Kit (Takara Bio, 632200) following the manufacturer’s protocol in order to equalize the amount of pseudovirus applied to cells across spike variants. Previously frozen pseudovirus aliquots were diluted into the kit reaction mix within the recommended linear range, incubated per instructions, and p24 concentrations (ng/mL) were calculated from the supplied standard curve.

### Infectivity assay

Infectivity was determined using HeLa-ACE2 cells and a luciferase reporter readout. Pseudovirus stocks were normalized by p24 ELISA to a common concentration of 227 ng/mL, set by the lowest-titer preparation, and then serially diluted; the neat, 1:5 and 1:25 dilutions of this normalized input are reported here. 25 µL of pseudovirus and 25 µL of complete DMEM were added to wells of a 96-well half-area plate (Corning #3688), followed by 50 µL of a HeLa-ACE2 cell suspension supplemented with DEAE-dextran at a final concentration of 20 µg/mL. Each spike variant was assayed in duplicate wells on each of two plates, one seeded at 1 × 10^5^ cells/mL and one at 2 × 10^5^ cells/mL, giving four values per variant per dilution; these are technical replicates of a single pseudovirus preparation. Wells receiving medium in place of pseudovirus served as the negative control. Plates were incubated for 48 h at 37 °C with 5% CO_2_. After incubation, the culture medium was removed and 25 µL of 1X lysis buffer (25 mM glycyl-glycine, pH 7.8; 15 mM MgSO_4_; 4 mM EGTA; 1% Triton X-100) was added to each well and incubated at room temperature for 20 min. Subsequently, 25 µL of Bright-Glo substrate (Promega, E2650) diluted 1:5 in lysis buffer was added, and luminescence was measured using an Agilent Synergy H2 plate reader.

### Structure preparation and molecular dynamics simulation production runs

We used the crystal structure of NJ RBD and cryo-EM structures of SARS-CoV-2 WT-A372del and WT-A372T RBDs as starting structures for molecular dynamics (MD) simulations. Starting structures for MD simulations were prepared in Molecular Operating Environment (Chemical Computing Group, version 2024.06) using the Protonate3D tool^48,49^. The structures were prepared using CHARMM-GUI^50,51^. The structure models were placed into cubic water boxes of TIP3P water molecules with a minimum wall distance to the protein of 12 Å and the charge was neutralized with K^+^ Cl^−^ ions up to a concentration of 0.15 M ^52^. For all simulations, parameters of the CHARMM36m force field were used^53^. We then performed 3 repetitions of 1 µs of classical molecular dynamics simulations for each RBD using AMBER24^54–56^. MD simulations were performed in an NpT ensemble using pmemd.cuda^57^. Bonds involving hydrogen atoms were restrained by applying the SHAKE algorithm allowing a time step of 2 fs^58^. The Langevin thermostat was used to maintain the temperature during simulations at 300 K with a collision frequency of 2 ps^−1^ and a Monte Carlo barostat with one volume change attempt per 100 steps^59–61^.

The interaction energies were calculated with cpptraj using the interaction energy (LIE) tool^54–56,62^. The electrostatic interaction energies were calculated for all frames of each simulation and provided the simulation-averages of these interactions. To calculate the interactions and interaction frequencies of the glycan-glycan and glycan-RBD, we used the GetContacts tool (<u>Stanford University;</u> https://getcontacts.github.io/). Cluster analysis was performed in cpptraj^54–56^. ChimeraX was used for visualization^63^.

### Mass spectrometry-based N-glycan analysis

DeGlyPHER^25,64^ was used to ascertain site-specific glycan occupancy and processivity on the examined glycoproteins.

### Proteinase K and trypsin treatment

Recombinant SARS-CoV-2 S-glycoprotein was exchanged to water using the Microcon Ultracel PL-10 centrifugal filter. Glycoprotein was reduced with 5 mM tris (2-carboxyethyl) phosphine hydrochloride (TCEP-HCl) and alkylated with 10 mM 2-Chloroacetamide in 100 mM ammonium acetate for 20 min at room temperature (RT, 24 °C). Glycoprotein was digested with 1:25 Proteinase K (PK) for 30 min at 37 °C and subsequently analyzed by LC-MS/MS.

### LC-MS/MS

Samples were analyzed on an Orbitrap Eclipse Tribrid mass spectrometer. Samples were injected directly onto a 25 cm, 100 μm ID column packed with BEH 1.7 μm C18 resin. Samples were separated at a flow rate of 300 nL/min on an EASY-nLC 1200 UHPLC. Buffers A and B were 0.1% formic acid in 5% and 80% acetonitrile, respectively. The following gradient was used: 1–25% B over 100 min, an increase to 40% B over 20 min, an increase to 90% B over another 10 min and held for 10 min at 90% B for a total run time of 140 min. The column was re-equilibrated with buffer A prior to the injection of the sample. Peptides were eluted from the tip of the column and nanosprayed directly into the mass spectrometer by application of 2.8 kV at the back of the column. The mass spectrometer was operated in a data-dependent mode. Full MS1 scans were collected in the Orbitrap at 120,000 resolution. The cycle time was set to 3s and, within this 3s, the most abundant ions per scan were selected for HCD MS/MS at 35 NCE. Dynamic exclusion was enabled with exclusion duration of 60 seconds and singly charged ions were excluded.

### LC-MS/MS Data Processing

Protein and peptide identification were carried out with the Integrated Proteomics Pipeline (IP2). Tandem mass spectra were extracted from raw files using RawConverter^65^ and searched with ProLuCID^66^ against a database comprising UniProt reviewed (Swiss-Prot) proteome for *Homo sapiens* (UP000005640), UniProt amino acid sequences for Endo H (P04067), PNGase F (Q9XBM8), and Proteinase K (P06873), amino acid sequences for the examined proteins, and a list of general protein contaminants. The search space included no cleavage specificity. Carbamidomethylation (+57.021460 C) was considered a static modification. Deamidation in the presence of H_2_^18^O (+2.988261 N), GlcNAc (+203.079373 N), oxidation (+15.994915 M), and N-terminal pyroglutamate formation (–17.026549 Q) were considered differential modifications. Data were searched with 50 ppm precursor ion tolerance and 50 ppm fragment ion tolerance. We utilized a target-decoy database search strategy to limit the false discovery rate to 1%, at the spectrum level^67^. A minimum of one peptide per protein, and no tryptic end per peptide for PK and one tryptic end per peptide for trypsin were required and precursor delta mass cut-off was fixed at 10 ppm. Statistical models for peptide mass modification (modstat) were applied. Census2^68^ label-free analysis was performed based on the precursor peak area, with a 10 ppm precursor mass tolerance and 0.1 min retention time tolerance. Data analysis using GlycoMSQuant^25^ was implemented to automate the analysis. GlycoMSQuant summed precursor peak areas across replicates, discarded peptides without NGS, discarded misidentified peptides when N-glycan remnant-mass modifications were localized to non-PNGS asparagines, and corrected/fixed N-glycan mislocalization where appropriate. Resultant PNGS were aligned to the SARS-CoV-2 (Wuhan-Hu-1, WT) S-protein sequence from UniProt (P0DTC2).

## Data Availability

The Cryo-EM data generated in this study have been deposited in the Electron Microscopy Data Bank (EMDB) with accession codes: EMD-90385 (SARS-CoV-2 WT A372T spike), EMD-90386 (SARS-CoV-2 WT A372del spike, flexible state), EMD-90387 (SARS-CoV-2 WT A372del spike, all-RBD-down state1), EMD-90388 (SARS-CoV-2 WT A372del spike, all-RBD-down state2), EMD-90389 (SARS-CoV-2 WT A372T spike-hACE2, global refinement 1), EMD-90390 (SARS-CoV-2 WT A372T spike-hACE2, global refinement 2), EMD-90391 (SARS-CoV-2 WT A372T spike-hACE2, local refinement), EMD-90392 (SARS-CoV-2 WT A372del spike-hACE2, global refinement 1), EMD-90393 (SARS-CoV-2 WT A372del spike-hACE2, global refinement 2), EMD-90394 (SARS-CoV-2 WT A372del spike-hACE2, global refinement 3), EMD-90395 (SARS-CoV-2 WT A372del spike-hACE2, local refinement), EMD-90396 (SARS-CoV-2 WT A372T spike-CV38-142, global refinement), EMD-90397 (SARS-CoV-2 WT A372T spike-CV38-142, local refinement), EMD-90398 (SARS-CoV-2 WT A372del spike-CV38-142, global refinement), EMD-90399 (SARS-CoV-2 WT A372del spike-CV38-142, local refinement), EMD-90400 (RaTG13 WT spike), EMD-90401 (RaTG13 WT T372A spike), EMD-90402 (RaTG13 WT T372del spike), EMD-90403 (Pangolin WT spike), EMD-90404 (Pangolin WT T372A spike), EMD-90405 (Pangolin WT T372del spike, all-RBD-down state), EMD-90406 (Pangolin WT T372del spike, flexible state), EMD-90407 (Pangolin WT T372A spike-hACE2, global refinement), EMD-90408 (Pangolin WT T372A spike-hACE2, local refinement), EMD-90409 (Pangolin WT T372del spike-hACE2, global refinement), EMD-90410 (Pangolin WT T372del spike-hACE2, local refinement), EMD-90411 (WIV1 WT spike), EMD-90412 (WIV1 WT T372A spike, all-RBD-down state), EMD-90413 (WIV1 WT T372A spike, flexible state), EMD-90414 (WIV1 WT T372del spike, flexible state 1), EMD-90415 (WIV1 WT T372del spike, flexible state 2), EMD-90421 (WIV1 WT spike-hACE2, global refinement), EMD-90416 (WIV1 WT spike-hACE2, local refinement), EMD-90417 (WIV1 WT T372A spike-hACE2, global refinement), EMD-90418 (WIV1 WT T372A spike-hACE2, local refinement), EMD-90419 (WIV1 WT T372del spike-hACE2, global refinement), and EMD-90420 (WIV1 WT T372del spike-hACE2, local refinement).

The associated atomic models generated in this study have been deposited in the RCSB Protein Data Bank (PDB) with PDB IDs: 40RA (SARS-CoV-2 WT A372T spike), 40RB (SARS-CoV-2 WT A372del spike, all-RBD-down state2), 40RC (SARS-CoV-2 WT A372T spike-hACE2, local refinement), 40RD (SARS-CoV-2 WT A372del spike-hACE2, local refinement), 40RE (SARS-CoV-2 WT A372T spike-CV38-142, local refinement), 40RF (SARS-CoV-2 WT A372del spike-CV38-142, local refinement), 40RG (RaTG13 WT spike), 40RH (RaTG13 WT T372A spike), 40RI (RaTG13 WT T372del spike), 40RJ (Pangolin WT spike), 40RK (Pangolin WT T372A spike), 40RL (Pangolin WT T372del spike), 40RM (Pangolin WT T372A spike-hACE2, local refinement), 40RN (Pangolin WT T372del spike-hACE2, local refinement), 40RO (WIV1 WT spike), 40RP (WIV1 WT T372A spike, all-RBD-down state), 40RQ (WIV1 WT spike-hACE2, local refinement), 40RR (WIV1 WT T372A spike-hACE2, local refinement), and 40RS (WIV1 WT T372del spike-hACE2, local refinement).

## Acknowledgements

We thank Hannah L. Turner and Charles A. Bowman for their help with electron microscopy, data acquisition and data processing. We thank Lauren Holden for her assistance with the manuscript. We thank Jeanne Matteson and Beverly Ellis for their contribution to mammalian cell culture. We thank Yuxuan Li for figure formatting.

## Author Contributions Statement

Z.F. conceived the study. S.B. (Sandhya Bangaru), M.Y., I.A.W., and A.B.W. supervised the study. Z.F. expressed recombinant proteins. Z.F. performed cryo-EM data collection. Z.F. processed the cryo-EM data and built the model. Z.F. and D.Z. performed binding assays and interpreted data. S.B. (Sabyasachi Baboo) and J.K.D. performed mass spectrometry-based glycan analysis and data interpretation. J.R.Y. supervised glycan analyses. T.M. and N.P. conducted pseudovirus infectivity assays. B.B. and D.R.B. supervised the infectivity assays. M.L.F.Q. and J.R.L. performed molecular dynamics simulations. M.C.J. provided wastewater surveillance data. M.C.J. and N.C.W. contributed to interpretation of the cryptic lineage background. Z.F., S.B. (Sandhya Bangaru), M.Y., I.A.W., and A.B.W. wrote the paper, and all authors reviewed and edited the paper. The funding was secured by M.Y., J.R.Y., D.R.B., I.A.W., and A.B.W.

