## Supplemental Information for "Structural and functional insights into a common sarbecovirus N-glycan introduced into the SARS-CoV-2 spike through a deletion"

```
                             343                       370 372
SARS-CoV-2 clade 1b
SARS-CoV-2        NITNLCPFGEVFNATRFASVYAWNRKRISNCVADYSVLYNSA-SFSTFKCYGVSPTKLND
NJ                --TKLCPFGEVFNATNFASVYAWNRKRISNCVADYSFLSNS--SFSTFKCYGVSHTKLND
Pangolin_GX       NITNLCPFGEVFNASKFASVYAWNRKRISNCVADYSVLYNST-SFSTFKCYGVSPTKLND
RaTG13            NITNLCPFGEVFNATTFASVYAWNRKRISNCVADYSVLYNST-SFSTFKCYGVSPTKLND
Pangolin_GD       NITNLCPFGEVFNATTFASVYAWNRKRISNCVADYSVLYNST-SFSTFKCYGVSPTKLND

SARS-CoV-1 clade 1a
LYRa11            NITNLCPFGEVFNATTFPSVYAWERKRISNCVADYSVLYNST-SFSTFKCYGVSAIKLND
Rs4084            NITNLCPFGEVFNATTFPSVYAWERKRISNCVADYSILYNST-SFSTFKCYGVSATKLND
Rs4231            NITNLCPFGEVFNATTFPSVYAWERKRISNCVADYSVLYNST-SFSTFKCYGVSATKLND
RsSHC014          NITNLCPFGEVFNATTFPSVYAWERKRISNCVADYSVLYNST-SFSTFKCYGVSATKLND
SARS-CoV-1        NITNLCPFGEVFNATKFPSVYAWERKKISNCVADYSVLYNST-FFSTFKCYGVSATKLND
WIV1              NITNLCPFGEVFNATTFPSVYAWERKRISNCVADYSVLYNST-SFSTFKCYGVSATKLND
Rs7327            NITNLCPFGEVFNATTFPSVYAWERKRISNCVADYSVLYNST-SFSTFKCYGVSATKLND
WIV16             NITNLCPFGEVFNATTFPSVYAWERKRISNCVADYSVLYNST-SFSTFKCYGVSATKLND

Asia sarbecovirus clade 2
ZXC21             NITNVCPFHKVFNATRFPSVYAWERTKISDCIADYTVFYNST-SFSTFKCYGVSPSKLID
Yunnan2011        NITNRCPFDRVFNASRFPSVYAWERTKISDCVADYTVLYNST-SFSTFKCYGVSPSKLID
Longquan-140      NITNRCPFDKVFNVTRFPNVYAWERTKISDCVADYTVLYNST-SFSTFKCYGVSPSKLID
HKU3-13           NITNRCPFDKVFNATRFPNVYAWERTKISDCVADYTVLYNST-SFSTFKCYGVSPSKLID
HKU3-1            NITNRCPFDKVFNATRFPNVYAWERTKISDCVADYTVLYNST-SFSTFKCYGVSPSKLID
GX2013            NITNRCPFDKVFNATRFPNVYAWERTKISDCVADYTVLYNST-SFSTFKCYGVSPSKLID
HKU3-8            NITNRCPFDRVFNASRFPSVYAWERTKISECVADYTVLYNST-SFSTFKCYGVSPSKLID
HuB2013           NITNRCPFDRVFNASRFPSVYAWERTKISDCVADYTVLYNST-SFSTFKCYGVSPSKLID
Shaanxi2011       NITNRCPFDKVFNATRFPSVYAWERTKISDCVADYTVLYNST-SFSTFKCYGVSPSKLID
279-2005          NITNRCPFDKVFNASRFPNVYAWERTKISDCVADYTVLYNST-SFSTFKCYGVSPSKLID
Rp3               NITNRCPFDKVFNATRFPNVYAWERTKISDCVADYTVLYNST-SFSTFKCYGVSPSKLID
As6526            NITNRCPFDKVFNATRFPSVYAWERTKISDCVADYTVLYNST-SFSTFKCYGVSPSKLID
Rs4237            NITNRCPFDKVFNASRFPNVYAWERTKISDCVADYTVLYNST-SFSTFKCYGVSPSKLID
Rs4081            NITNRCPFDKVFNASRFPNVYAWERTKISDCVADYTVLYNST-SFSTFKCYGVSPSKLID
RmYN02            NITNFCPFDKVFNATRFPNVYAWQRTKISDCIADYTVLYNST-SFSTFKCYGVSPSKLID
YN2013            NITNRCPFDSIFNASRFPSVYAWERTKISDCVADYTVLYNST-LFSTFKCYGVSPSKLID
Rf4092            NITNLCPFDAVFNATRFPSVYAWERVKISNCVADYTAFYNST-SFSTFKCYGVSPSKLID
ZC45              NITNVCPFHKVFNATRFPSVYAWERTKISDCIADYTVFYNST-SFSTFKCYGVSPSKLID
273-2005          NITNLCPFDKVFNATRFPSVYAWERTKISDCVADYTVFYNST-SFSTFNCYGVSPSKLID
JL2012            NITNVCPFDKVFNATRFPSVYAWERTKISDCVADYTVFYNST-SFSTFNCYGVSPSKLID
Rf1               NITNLCPFDKVFNATRFPSVYAWERTKISDCVADYTVFYNST-SFSTFNCYGVSPSKLID
HeB2013           NITNLCPFDKVFNATRFPSVYAWERTKISDCVADYTVFYNST-SFSTFNCYGVSPSKLID
Rs4247            NITNRCPFDKVFNASRFPNVYAWERTKISDCVADYTVLYNST-SFSTFKCYGVSPSKLID

clade 3
BM48-31           NITQLCPFNEVFNITSFPSVYAWERMRITNCVADYSVLYNSSASFSTFQCYGVSPTKLND
BtKY72            NITNLCPFGQVFNASNFPSVYAWERLRISDCVADYAVLYNSSSSFSTFKCYGVSPTKLND
                    *: ***  :** : * .****:* :*::*:***: : **   ****:*****  ** *
```

**Supplementary Fig. 1. Sequence alignment of sarbecoviruses.** The alignment illustrates the sequence conservation around residues 343 and 370 (SARS-CoV-2 numbering) across diverse sarbecovirus lineages. The conserved asparagine (N) residues at positions 343 and 370 are emphasized with a yellow background and bold text. Residues comprising the canonical N-linked glycosylation sequons (N-X-S/T) are colored in red. Viral clades are annotated and color-coded on the left margin. Residues identical in all aligned sequences are labeled by an asterisk, whereas a colon and a period indicate strongly similar and less similar sequences, respectively. The sequence alignment was performed with Clustal Omega[1].

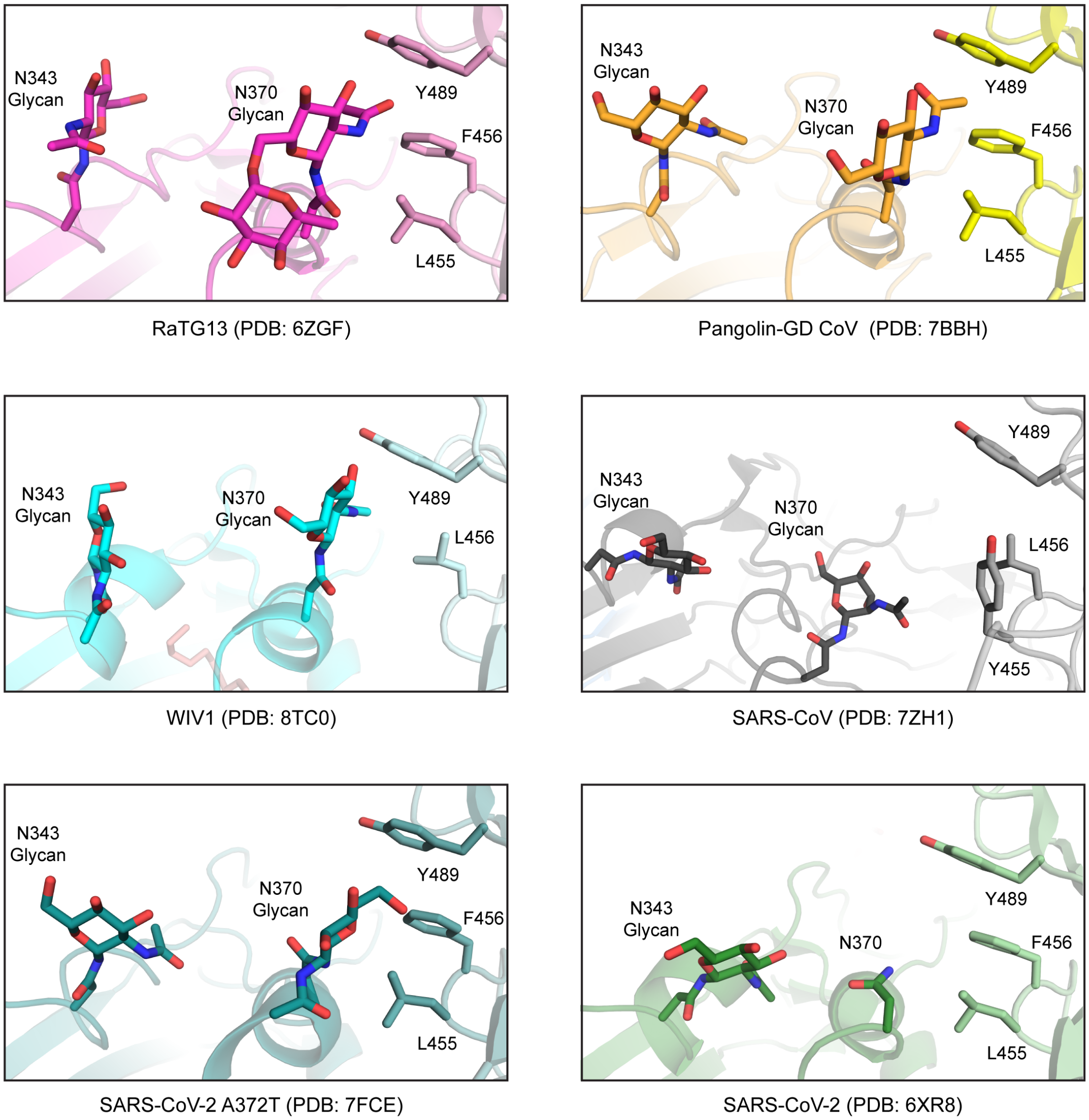

**Supplementary Fig. 2. Structural comparison of N370 glycan across various sarbecovirus spikes.** Detailed side-chain conformations of the N343 and N370 glycans are presented alongside interacting residues L/Y455, F/L456, and Y489 from the adjacent RBD protomer for RaTG13 (PDB: 6ZGF, magenta), Pangolin-GD CoV (PDB: 7BBH, orange), WIV1 (PDB: 8TC0, cyan), SARS-CoV (PDB: 7ZH1, gray), SARS-CoV-2 A372T (PDB: 7FCE, teal), and SARS-CoV-2 (PDB: 6XR8, green)[2-7]. All structures are aligned in the same orientation. Notably, the SARS-CoV-2 spike lacks the N370 glycosylation motif, resulting in an unglycosylated N370 residue.

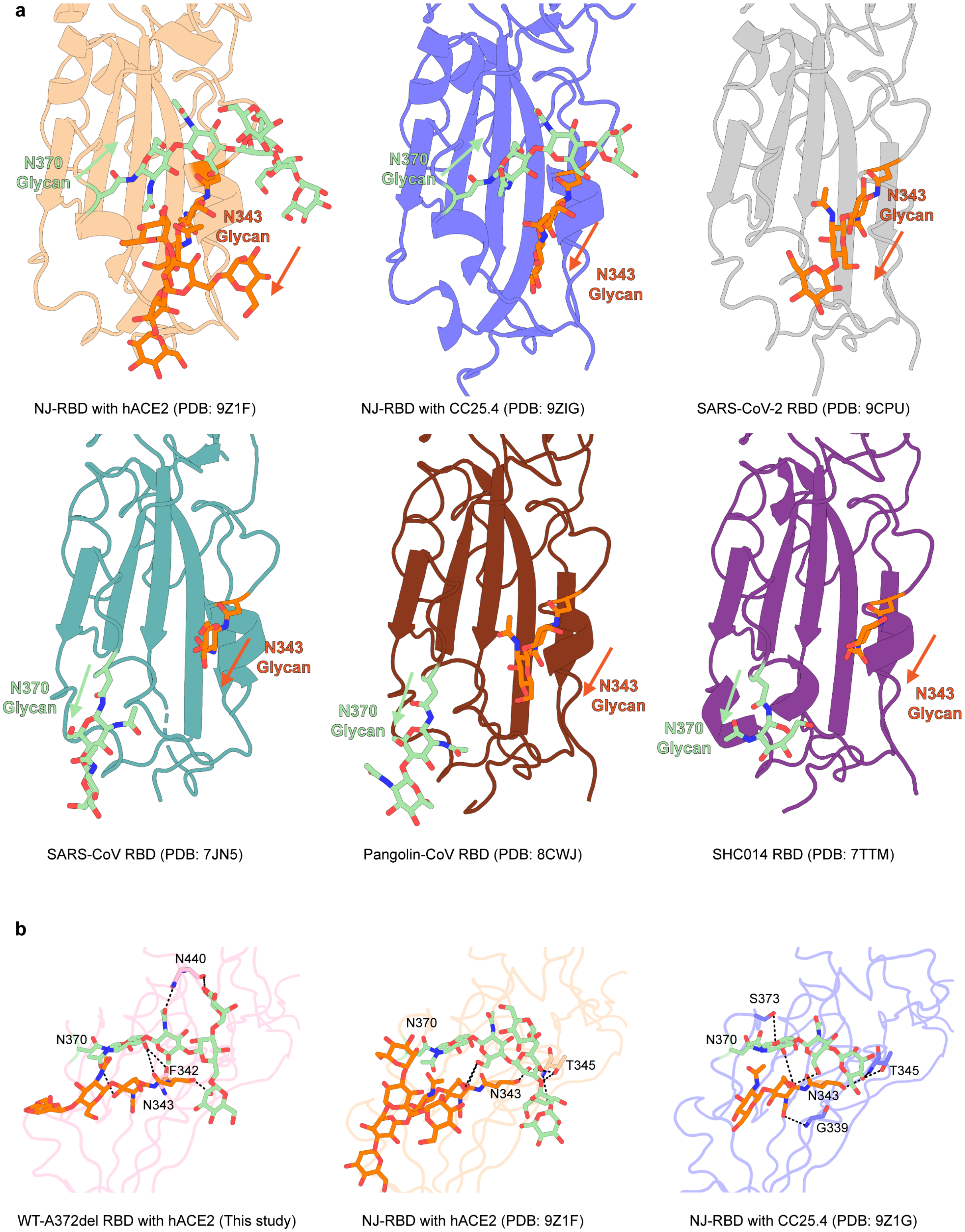

a
N370 Glycan
N343 Glycan
NJ-RBD with hACE2 (PDB: 9Z1F)
N370 Glycan
N343 Glycan
NJ-RBD with CC25.4 (PDB: 9ZIG)
N343 Glycan
SARS-CoV-2 RBD (PDB: 9CPU)
N370 Glycan
N343 Glycan
SARS-CoV RBD (PDB: 7JN5)
N370 Glycan
N343 Glycan
Pangolin-CoV RBD (PDB: 8CWJ)
N370 Glycan
N343 Glycan
SHC014 RBD (PDB: 7TTM)
b
N440
N370
F342
N343
WT-A372del RBD with hACE2 (This study)
N370
T345
N343
NJ-RBD with hACE2 (PDB: 9Z1F)
S373
N370
T345
N343
G339
NJ-RBD with CC25.4 (PDB: 9Z1G)

**Supplementary Fig. 3. Structural comparison of N343 and N370 glycans in various sarbecovirus RBDs.** N343 and N370 glycans are shown as sticks and colored in orange and pale green, respectively, with their orientations indicated by arrows.

**a**, Detailed conformations of the N343 and N370 glycans in the NJ-RBD bound to hACE2 (PDB: 9Z1F, green), NJ-RBD bound to the CC25.4 antibody (PDB: 9Z1G, purple-blue), SARS-CoV-2 RBD (PDB: 9CPU, light gray), SARS-CoV RBD (PDB: 7JN5, teal), Pangolin-CoV RBD (PDB: 8CWJ, brown), and SHC014 RBD (PDB: 7TTM, purple)[8-12]. All structures are aligned in the same orientation. Notably, the SARS-CoV-2 RBD lacks the N370 glycosylation site.

**b**, Intra-chain hydrogen bonds between the N343 and N370 glycans in the WT-A372del RBD bound to hACE2 (left), NJ-RBD bound to hACE2 (middle, PDB: 9Z1F), and NJ-RBD bound to CC25.4 (right, PDB: 9Z1G). Hydrogen bonds are shown as black dashed lines, with participating RBD residues displayed and labeled.

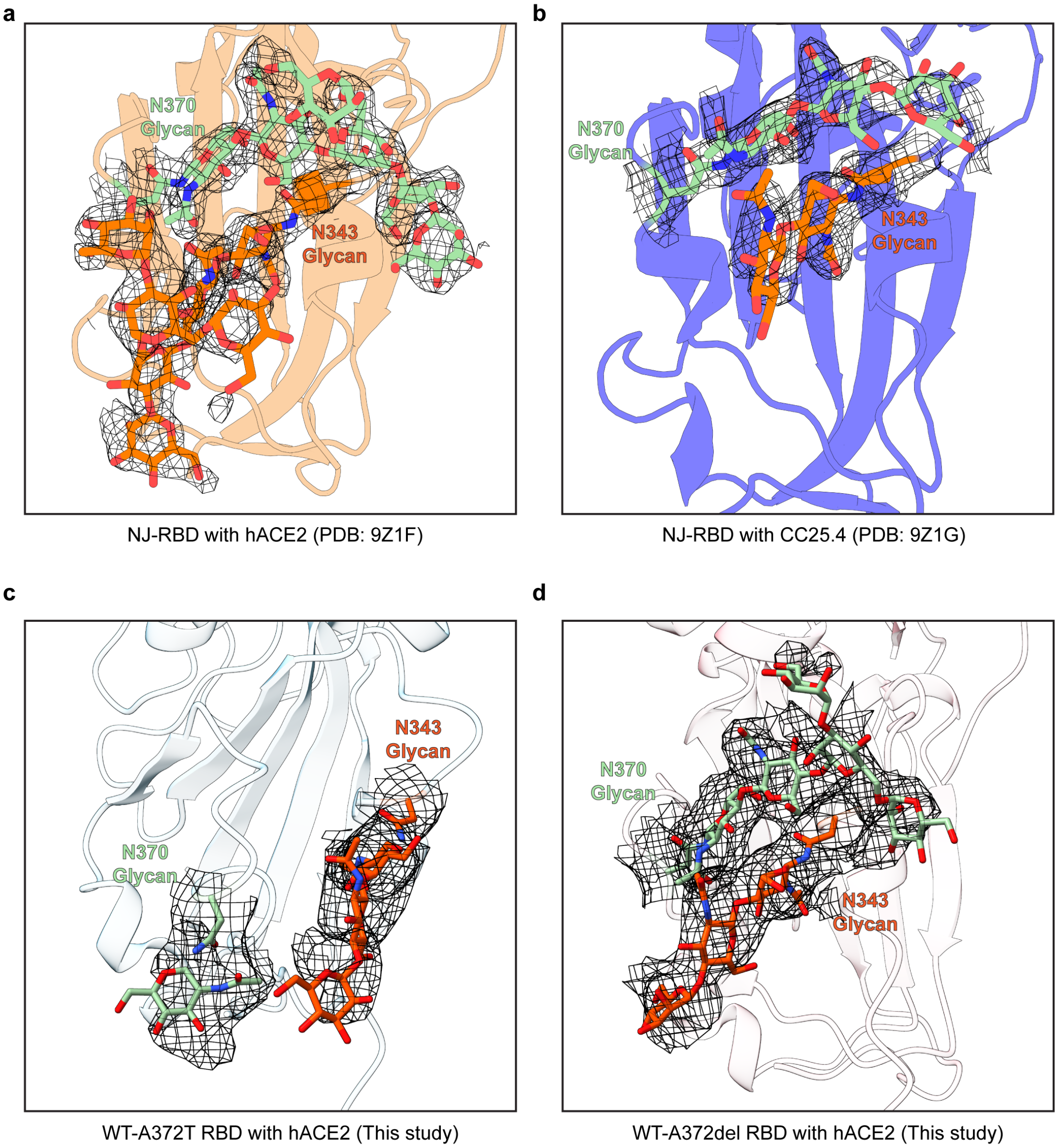

**Supplementary Fig. 4. Electron density and cryo-EM maps of the N343 and N370 glycans.** The N343 and N370 glycans are displayed as sticks and shown in orange and pale green, respectively.

**a**,**b**, $2F_o$-$F_c$ electron density maps of the N343 and N370 glycans in the crystal structure of NJ-RBD in complex with hACE2 (**a**, PDB: 9Z1F) and antibody CC25.4 (**b**, PDB: 9Z1G), contoured at a 1 σ level and represented in black meshes.

**c**,**d**, Cryo-EM maps of hACE2 in complex with WT-A372T (**c**) and WT-A372del (**d**) RBDs, showing only the density around the N343 and N370 glycans, contoured at thresholds of 0.09 and 0.07, corresponding to 8.6 $\sigma$ and 7.5 $\sigma$, respectively, and shown as black meshes. The map is displayed only within 2.8 Å of the glycans and the Asn343 and Asn370 side chains; hACE2 is omitted for clarity.

### Schematic representation of the cryo-EM processing workflow in CryoSPARC (WT-A372del S and WT-A372T S)

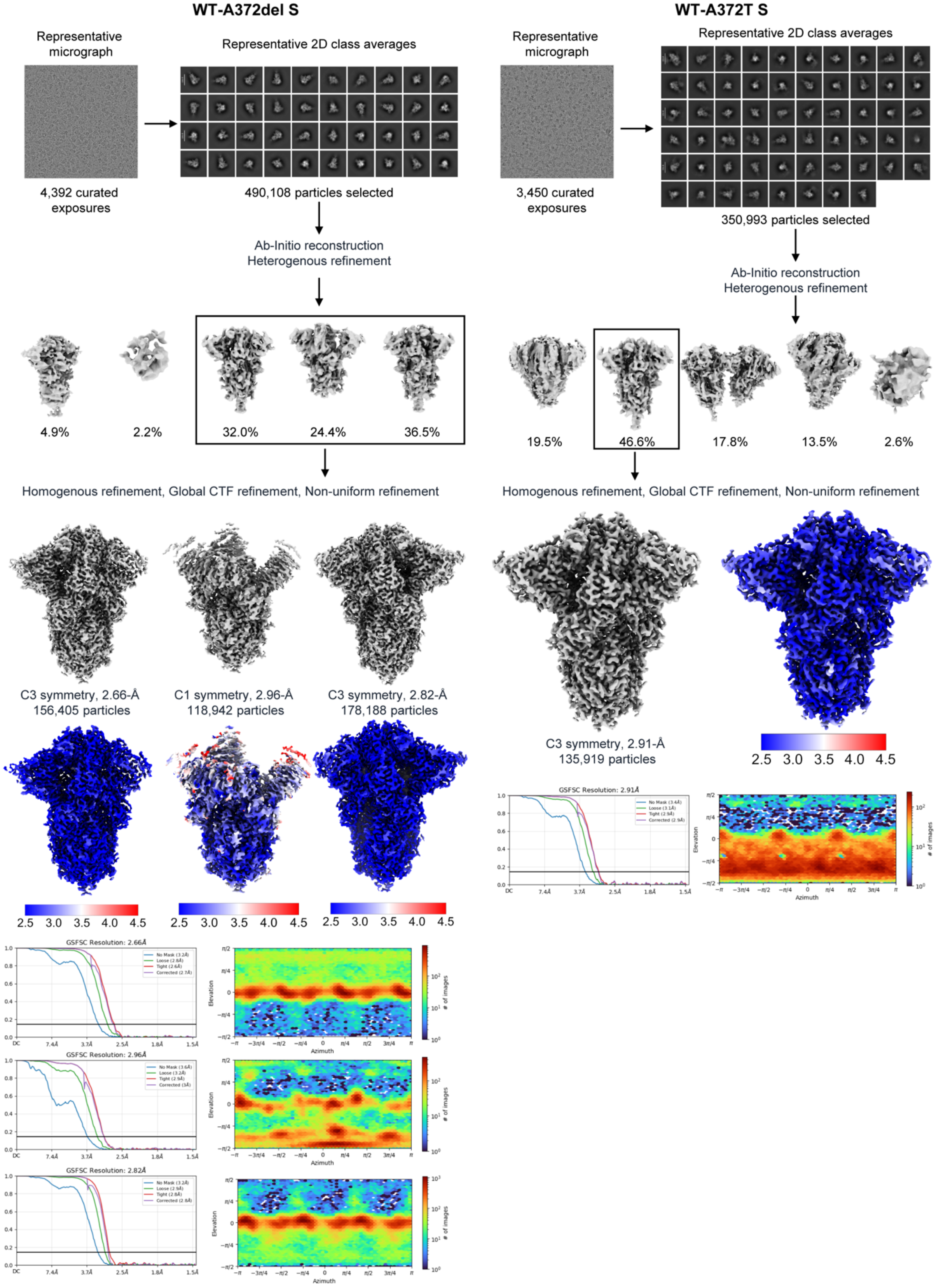

**Supplementary Fig. 5.  Schematic representation of the cryo-EM processing workflow for SARS-CoV-2 WT-A372del and WT-A372T apo spike.** The cryoSPARC workflow included initial processing steps (motion correction, CTF estimation, micrograph selection, particle picking, and selection based on 2D classification and heterogenous refinement). Selected high-quality classes (indicated by bounding boxes) were then subjected to homogeneous refinement, global CTF refinement, and non-uniform refinement to generate the final 3D reconstructions.
The applied symmetry (C1 or C3), final particle counts, and resolutions are labeled for each reconstruction. The lower panels display the corresponding local resolution estimation maps, Fourier shell correlation (FSC) curves, and angular distribution plots to validate the final maps.

### Schematic representation of the cryo-EM processing workflow in CryoSPARC (WT-A372del S + hACE2)

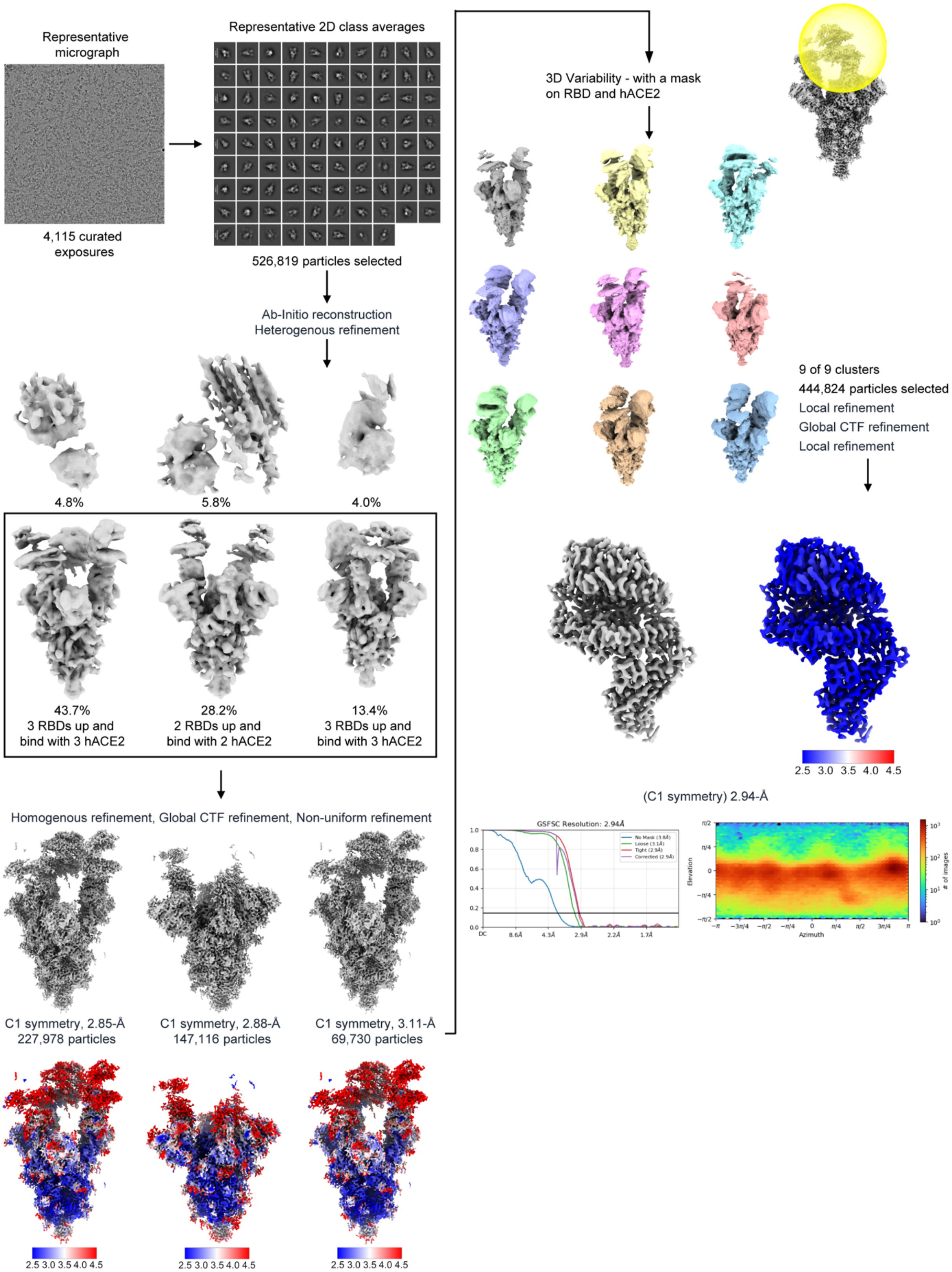

**Supplementary Fig. 6. Schematic representation of the cryo-EM processing workflow for the SARS-CoV-2 WT-A372del spike in complex with hACE2.** The cryoSPARC workflow included initial processing steps (motion correction, CTF estimation, micrograph selection, particle picking, and selection based on 2D classification and heterogenous refinement). Selected high-quality classes (indicated by bounding boxes) were then subjected to homogeneous refinement, global CTF refinement, and non-uniform refinement.

To better resolve the dynamic receptor-binding interface, 3D variability analysis was performed using a mask covering the RBD and hACE2 (highlighted by the transparent yellow sphere). The particles were separated into nine clusters to classify their continuous conformational flexibility. All nine clusters showing hACE2 density were selected for further local refinement, which was used for model building. The corresponding local resolution estimation maps, the FSC curve, and the angular distribution plot are displayed to validate the reconstructions.

### Schematic representation of the cryo-EM processing workflow in CryoSPARC (WT-A372T S + hACE2)

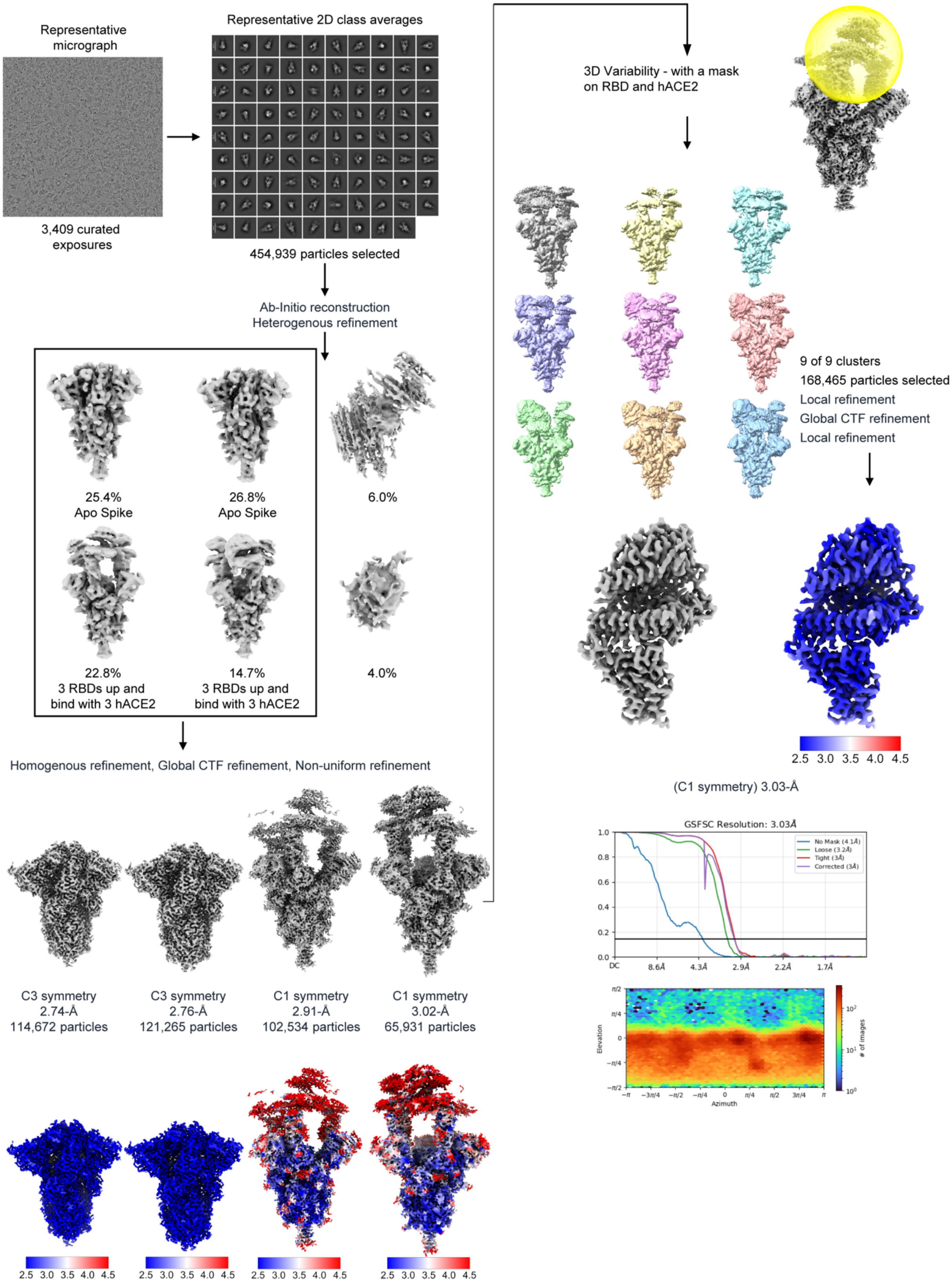

**Supplementary Fig. 7. Schematic representation of the cryo-EM processing workflow for the SARS-CoV-2 WT-A372T spike in complex with hACE2.** The cryoSPARC workflow included initial processing steps (motion correction, CTF estimation, micrograph selection, particle picking, and selection based on 2D classification and heterogenous refinement). Selected high-quality classes (indicated by bounding boxes) were then subjected to homogeneous refinement, global CTF refinement, and non-uniform refinement.

To better resolve the dynamic receptor-binding interface, 3D variability analysis was performed using a mask covering the RBD and hACE2 (highlighted by the transparent yellow sphere). The particles were separated into nine clusters to classify their continuous conformational flexibility. All nine clusters showing hACE2 density were selected for further local refinement, which was used for model building. The corresponding local resolution estimation maps, the FSC curve, and the angular distribution plot are displayed to validate the reconstructions.

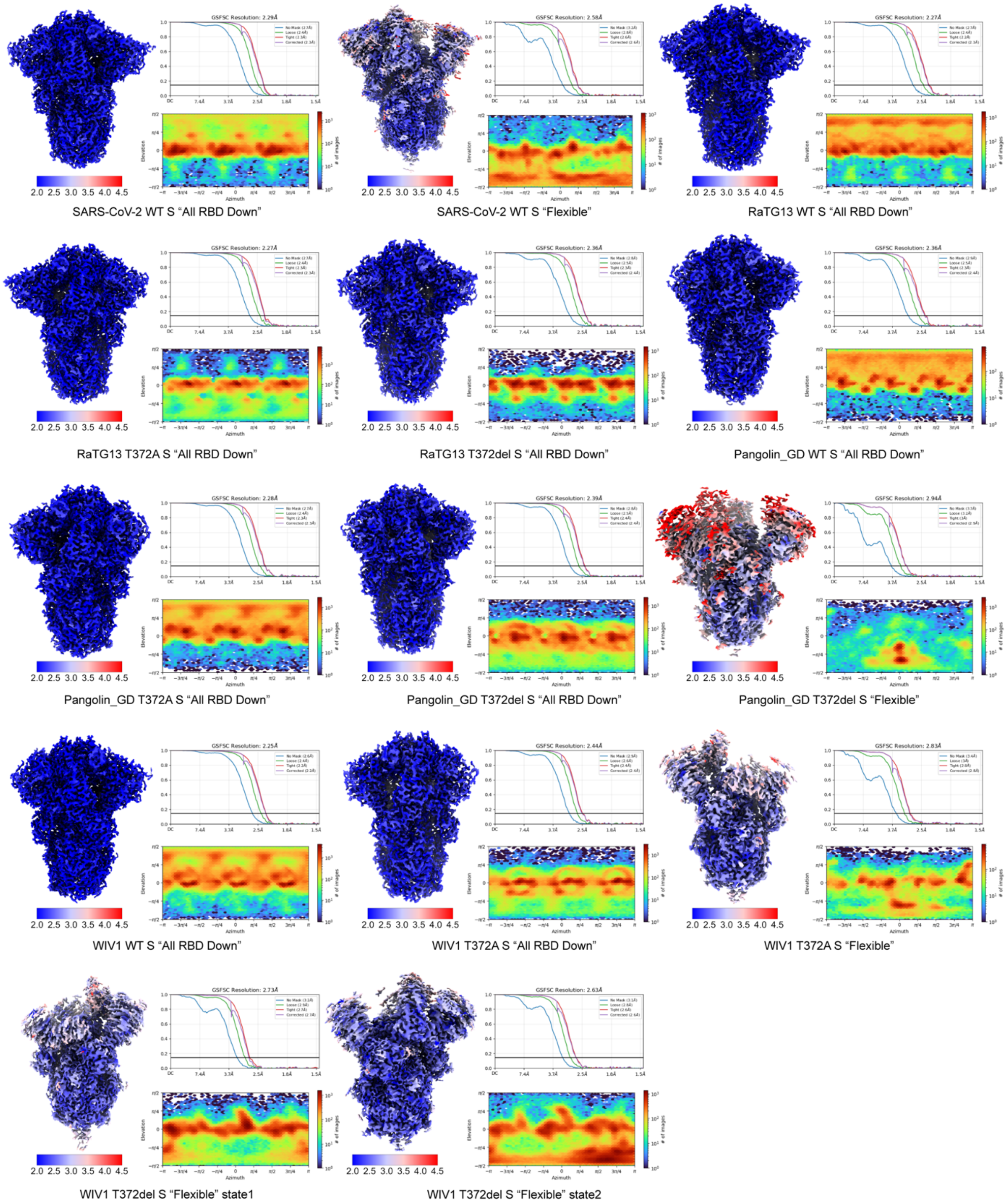

**Supplementary Fig. 8. Local resolution estimation, FSC curves, and angular distributions of the cryo-EM reconstructions.** Local resolution estimation maps, FSC curves, and angular distribution plots are displayed for the final cryo-EM maps of the various sarbecovirus spike conformational states. The 3D density maps are colored according to their estimated local resolution, with blue indicating higher-resolution regions (2.0 Å) and red indicating lower-resolution regions (4.5 Å).

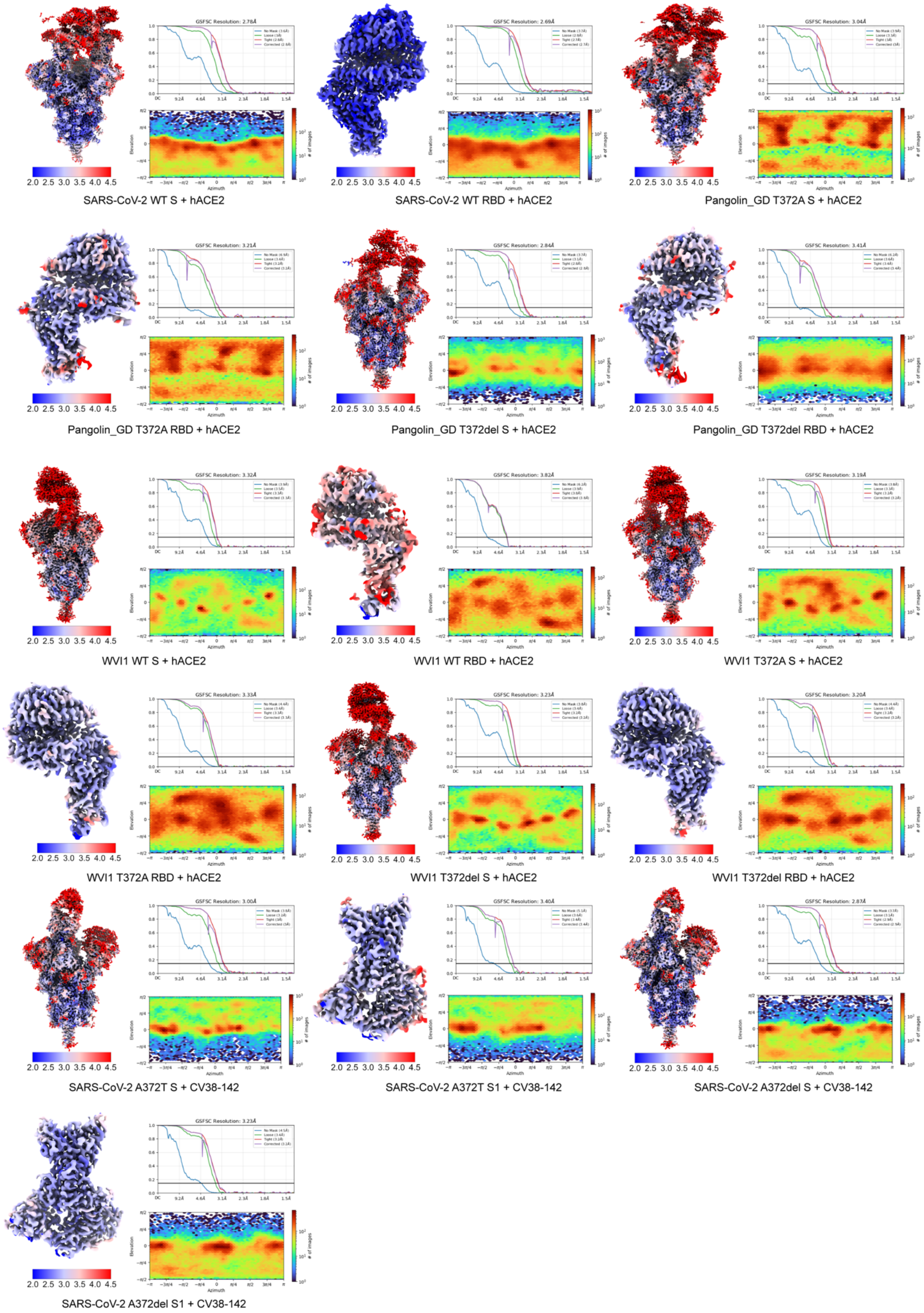

GSFSC Resolution: 2.78Å
No Mask (3.6Å)
Loose (3Å)
Tight (2.8Å)
Corrected (2.8Å)
1.0 0.8 0.6 0.4 0.2 0.0
DC 9.2Å 4.6Å 3.1Å 2.3Å 1.8Å 1.5Å
Elevation
π/2 π/4 0 −π/4 −π/2
Azimuth
−π −3π/4 −π/2 −π/4 0 π/4 π/2 3π/4 π
# of images
$10^2$ $10^1$ $10^0$
2.0 2.5 3.0 3.5 4.0 4.5
SARS-CoV-2 WT S + hACE2

GSFSC Resolution: 2.69Å
No Mask (3.7Å)
Loose (2.8Å)
Tight (2.7Å)
Corrected (2.7Å)
1.0 0.8 0.6 0.4 0.2 0.0
DC 9.2Å 4.6Å 3.1Å 2.3Å 1.8Å 1.5Å
Elevation
π/2 π/4 0 −π/4 −π/2
Azimuth
−π −3π/4 −π/2 −π/4 0 π/4 π/2 3π/4 π
# of images
$10^3$ $10^2$ $10^1$ $10^0$
2.0 2.5 3.0 3.5 4.0 4.5
SARS-CoV-2 WT RBD + hACE2

GSFSC Resolution: 3.04Å
No Mask (3.9Å)
Loose (3.3Å)
Tight (3Å)
Corrected (3Å)
1.0 0.8 0.6 0.4 0.2 0.0
DC 9.2Å 4.6Å 3.1Å 2.3Å 1.8Å 1.5Å
Elevation
π/2 π/4 0 −π/4 −π/2
Azimuth
−π −3π/4 −π/2 −π/4 0 π/4 π/2 3π/4 π
# of images
$10^2$ $10^1$ $10^0$
2.0 2.5 3.0 3.5 4.0 4.5
Pangolin_GD T372A S + hACE2

GSFSC Resolution: 3.21Å
No Mask (6.9Å)
Loose (3.4Å)
Tight (3.2Å)
Corrected (3.2Å)
1.0 0.8 0.6 0.4 0.2 0.0
DC 9.2Å 4.6Å 3.1Å 2.3Å 1.8Å 1.5Å
Elevation
π/2 π/4 0 −π/4 −π/2
Azimuth
−π −3π/4 −π/2 −π/4 0 π/4 π/2 3π/4 π
# of images
$10^2$ $10^1$ $10^0$
2.0 2.5 3.0 3.5 4.0 4.5
Pangolin_GD T372A RBD + hACE2

GSFSC Resolution: 2.84Å
No Mask (3.7Å)
Loose (3.1Å)
Tight (2.8Å)
Corrected (2.8Å)
1.0 0.8 0.6 0.4 0.2 0.0
DC 9.2Å 4.6Å 3.1Å 2.3Å 1.8Å 1.5Å
Elevation
π/2 π/4 0 −π/4 −π/2
Azimuth
−π −3π/4 −π/2 −π/4 0 π/4 π/2 3π/4 π
# of images
$10^3$ $10^2$ $10^1$ $10^0$
2.0 2.5 3.0 3.5 4.0 4.5
Pangolin_GD T372del S + hACE2

GSFSC Resolution: 3.41Å
No Mask (6.2Å)
Loose (3.6Å)
Tight (3.4Å)
Corrected (3.4Å)
1.0 0.8 0.6 0.4 0.2 0.0
DC 9.2Å 4.6Å 3.1Å 2.3Å 1.8Å 1.5Å
Elevation
π/2 π/4 0 −π/4 −π/2
Azimuth
−π −3π/4 −π/2 −π/4 0 π/4 π/2 3π/4 π
# of images
$10^3$ $10^2$ $10^1$ $10^0$
2.0 2.5 3.0 3.5 4.0 4.5
Pangolin_GD T372del RBD + hACE2

GSFSC Resolution: 3.32Å
No Mask (3.9Å)
Loose (3.5Å)
Tight (3.3Å)
Corrected (3.3Å)
1.0 0.8 0.6 0.4 0.2 0.0
DC 9.2Å 4.6Å 3.1Å 2.3Å 1.8Å 1.5Å
Elevation
π/2 π/4 0 −π/4 −π/2
Azimuth
−π −3π/4 −π/2 −π/4 0 π/4 π/2 3π/4 π
# of images
$10^2$ $10^1$ $10^0$
2.0 2.5 3.0 3.5 4.0 4.5
WVI1 WT S + hACE2

GSFSC Resolution: 3.82Å
No Mask (6.2Å)
Loose (3.9Å)
Tight (3.8Å)
Corrected (3.8Å)
1.0 0.8 0.6 0.4 0.2 0.0
DC 9.2Å 4.6Å 3.1Å 2.3Å 1.8Å 1.5Å
Elevation
π/2 π/4 0 −π/4 −π/2
Azimuth
−π −3π/4 −π/2 −π/4 0 π/4 π/2 3π/4 π
# of images
$10^2$ $10^1$ $10^0$
2.0 2.5 3.0 3.5 4.0 4.5
WVI1 WT RBD + hACE2

GSFSC Resolution: 3.19Å
No Mask (3.8Å)
Loose (3.3Å)
Tight (3.2Å)
Corrected (3.2Å)
1.0 0.8 0.6 0.4 0.2 0.0
DC 9.2Å 4.6Å 3.1Å 2.3Å 1.8Å 1.5Å
Elevation
π/2 π/4 0 −π/4 −π/2
Azimuth
−π −3π/4 −π/2 −π/4 0 π/4 π/2 3π/4 π
# of images
$10^2$ $10^1$ $10^0$
2.0 2.5 3.0 3.5 4.0 4.5
WVI1 T372A S + hACE2

GSFSC Resolution: 3.33Å
No Mask (4.4Å)
Loose (3.4Å)
Tight (3.3Å)
Corrected (3.3Å)
1.0 0.8 0.6 0.4 0.2 0.0
DC 9.2Å 4.6Å 3.1Å 2.3Å 1.8Å 1.5Å
Elevation
π/2 π/4 0 −π/4 −π/2
Azimuth
−π −3π/4 −π/2 −π/4 0 π/4 π/2 3π/4 π
# of images
$10^2$ $10^1$ $10^0$
2.0 2.5 3.0 3.5 4.0 4.5
WVI1 T372A RBD + hACE2

GSFSC Resolution: 3.23Å
No Mask (3.8Å)
Loose (3.4Å)
Tight (3.2Å)
Corrected (3.2Å)
1.0 0.8 0.6 0.4 0.2 0.0
DC 9.2Å 4.6Å 3.1Å 2.3Å 1.8Å 1.5Å
Elevation
π/2 π/4 0 −π/4 −π/2
Azimuth
−π −3π/4 −π/2 −π/4 0 π/4 π/2 3π/4 π
# of images
$10^2$ $10^1$ $10^0$
2.0 2.5 3.0 3.5 4.0 4.5
WVI1 T372del S + hACE2

GSFSC Resolution: 3.20Å
No Mask (4.4Å)
Loose (3.4Å)
Tight (3.2Å)
Corrected (3.2Å)
1.0 0.8 0.6 0.4 0.2 0.0
DC 9.2Å 4.6Å 3.1Å 2.3Å 1.8Å 1.5Å
Elevation
π/2 π/4 0 −π/4 −π/2
Azimuth
−π −3π/4 −π/2 −π/4 0 π/4 π/2 3π/4 π
# of images
$10^2$ $10^1$ $10^0$
2.0 2.5 3.0 3.5 4.0 4.5
WVI1 T372del RBD + hACE2

GSFSC Resolution: 3.00Å
No Mask (3.8Å)
Loose (3.2Å)
Tight (3Å)
Corrected (3Å)
1.0 0.8 0.6 0.4 0.2 0.0
DC 9.2Å 4.6Å 3.1Å 2.3Å 1.8Å 1.5Å
Elevation
π/2 π/4 0 −π/4 −π/2
Azimuth
−π −3π/4 −π/2 −π/4 0 π/4 π/2 3π/4 π
# of images
$10^3$ $10^2$ $10^1$ $10^0$
2.0 2.5 3.0 3.5 4.0 4.5
SARS-CoV-2 A372T S + CV38-142

GSFSC Resolution: 3.40Å
No Mask (5.1Å)
Loose (3.6Å)
Tight (3.4Å)
Corrected (3.4Å)
1.0 0.8 0.6 0.4 0.2 0.0
DC 9.2Å 4.6Å 3.1Å 2.3Å 1.8Å 1.5Å
Elevation
π/2 π/4 0 −π/4 −π/2
Azimuth
−π −3π/4 −π/2 −π/4 0 π/4 π/2 3π/4 π
# of images
$10^2$ $10^1$ $10^0$
2.0 2.5 3.0 3.5 4.0 4.5
SARS-CoV-2 A372T S1 + CV38-142

GSFSC Resolution: 2.87Å
No Mask (3.7Å)
Loose (3.1Å)
Tight (2.9Å)
Corrected (2.9Å)
1.0 0.8 0.6 0.4 0.2 0.0
DC 9.2Å 4.6Å 3.1Å 2.3Å 1.8Å 1.5Å
Elevation
π/2 π/4 0 −π/4 −π/2
Azimuth
−π −3π/4 −π/2 −π/4 0 π/4 π/2 3π/4 π
# of images
$10^2$ $10^1$ $10^0$
2.0 2.5 3.0 3.5 4.0 4.5
SARS-CoV-2 A372del S + CV38-142

GSFSC Resolution: 3.23Å
No Mask (4.5Å)
Loose (3.4Å)
Tight (3.2Å)
Corrected (3.2Å)
1.0 0.8 0.6 0.4 0.2 0.0
DC 9.2Å 4.6Å 3.1Å 2.3Å 1.8Å 1.5Å
Elevation
π/2 π/4 0 −π/4 −π/2
Azimuth
−π −3π/4 −π/2 −π/4 0 π/4 π/2 3π/4 π
# of images
$10^2$ $10^1$ $10^0$
2.0 2.5 3.0 3.5 4.0 4.5
SARS-CoV-2 A372del S1 + CV38-142

**Supplementary Fig. 9. Local resolution estimation, FSC curves, and angular distributions of the cryo-EM reconstructions.** Local resolution estimation maps, FSC curves, and angular distribution plots are displayed for the final cryo-EM maps of the various sarbecovirus spike and RBD complexes (bound to hACE2 or the CV38-142 Fab). The 3D density maps are colored according to their estimated local resolution, with blue indicating higher-resolution regions (2.0 Å) and red indicating lower-resolution regions (4.5 Å).

**A**

| Glycan-glycan interaction energies | | | |
| --- | --- | --- | --- |
| Glycan N343-N370 | NJ RBD | WT-A372del RBD | WT-A372T RBD |
| Electrostatics | −4.83 ± 6.99 | −6.75 ± 6.32 | −1.25 ± 3.54 |
| Van der Waals | −3.42 ± 4.23 | −6.24 ± 3.64 | −1.09 ± 2.58 |

**B**

**Interaction Frequency of RBD with Glycans**

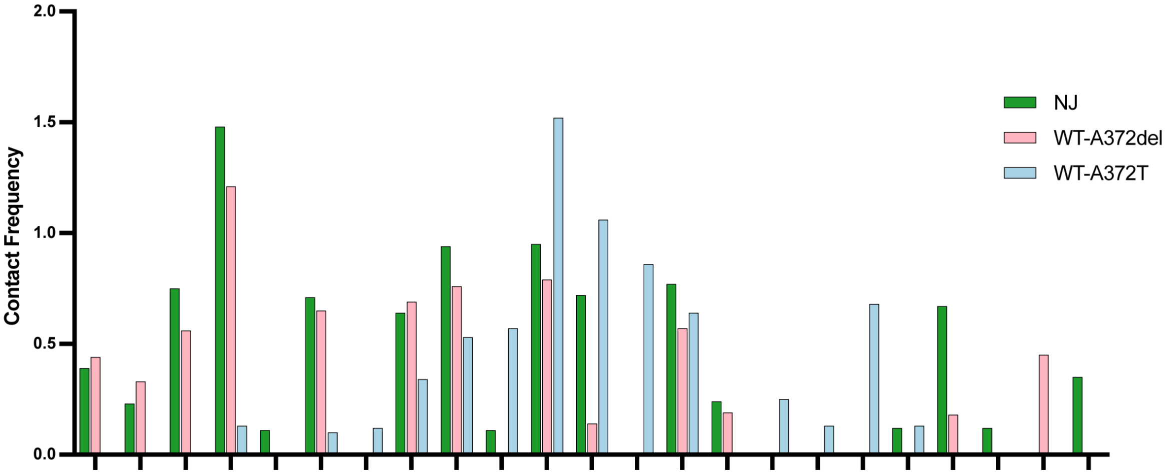

| | 339 | 340 | 342 | 343 | 345 | 364 | 365 | 366 | 367 | 369 | 370 | 371 | 372 | 373 | 374 | 377 | 383 | 385 | 388 | 436 | 437 | 440 | 508 |
| --- | --- | --- | --- | --- | --- | --- | --- | --- | --- | --- | --- | --- | --- | --- | --- | --- | --- | --- | --- | --- | --- | --- | --- |
| WT-A372del | G | E | F | N | T | D | Y | S | V | Y | N | S | - | S | F | F | S | T | N | W | N | N | Y |
| WT-A372T | G | E | F | N | T | D | Y | S | V | Y | N | S | T | S | F | F | S | T | N | W | N | N | Y |
| NJ | G | E | F | N | T | D | Y | S | F | S | N | S | - | S | F | F | S | T | N | W | N | T | R |

**C**

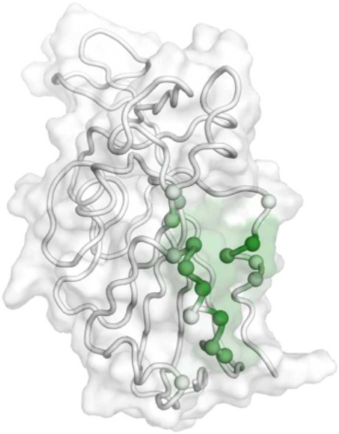

NJ RBD

**D**

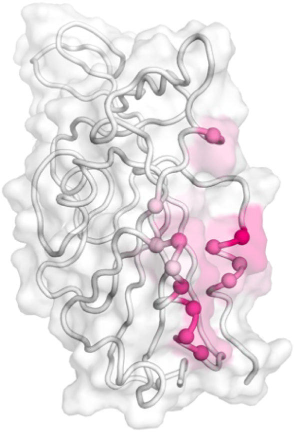

WT-A372del RBD

**E**

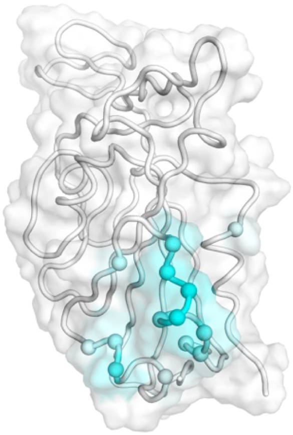

WT-A372T RBD

**Supplementary Fig. 10. MD simulation analysis of glycan-glycan and RBD-glycan interactions. a**, Summary of the electrostatic and van der Waals interaction energies (kcal/mol) between the N343 and N370 glycans in the NJ, WT-A372del, and WT-A372T RBDs. Values represent the mean ± standard deviation calculated over the MD simulation trajectories. **b**, Bar plot detailing the interaction frequencies of specific RBD residues with the glycans. The Y-axis indicates the contact frequency, while the X-axis corresponds to the RBD residues. The bars are color-coded by RBD variant: NJ (green), WT-A372del (pink), and WT-A372T (cyan). **c–e**, Structural mapping of the RBD-glycan contacts on the NJ (**c**), WT-A372del (**d**), and WT-A372T (**e**) RBDs. The RBDs are displayed as transparent gray surfaces overlaid on ribbon models. Residues that contact the glycans are highlighted as colored spheres (green, pink, and cyan, respectively), with darker color intensities indicating a higher frequency of contact during the simulations.

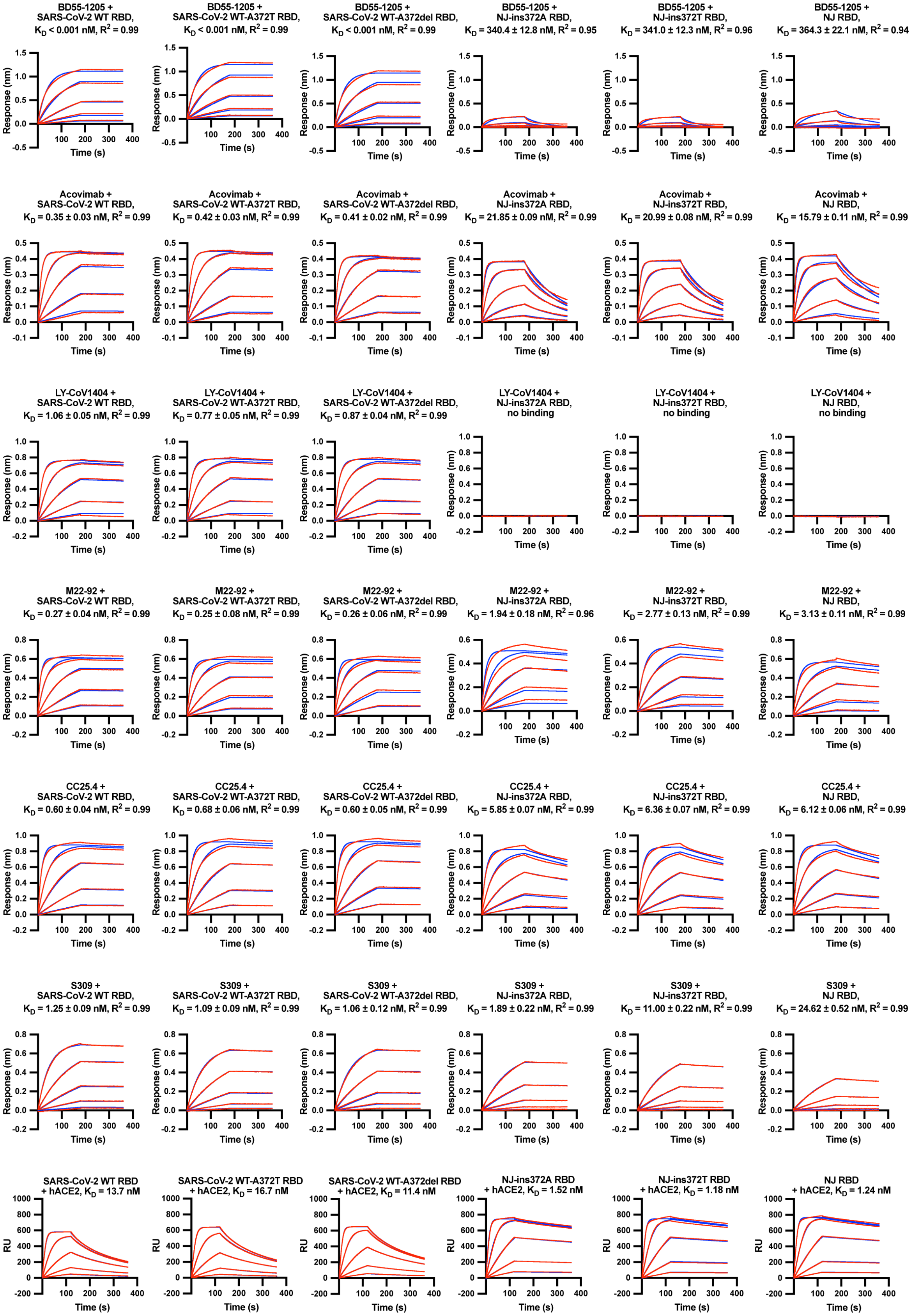

BD55-1205 + SARS-CoV-2 WT RBD, $K_D$ < 0.001 nM, $R^2$ = 0.99
Response (nm): 1.5 1.0 0.5 0.0 -0.5
Time (s): 100 200 300 400
BD55-1205 + SARS-CoV-2 WT-A372T RBD, $K_D$ < 0.001 nM, $R^2$ = 0.99
Response (nm): 1.5 1.0 0.5 0.0 -0.5
Time (s): 100 200 300 400
BD55-1205 + SARS-CoV-2 WT-A372del RBD, $K_D$ < 0.001 nM, $R^2$ = 0.99
Response (nm): 1.5 1.0 0.5 0.0 -0.5
Time (s): 100 200 300 400
BD55-1205 + NJ-ins372A RBD, $K_D$ = 340.4 ± 12.8 nM, $R^2$ = 0.95
Response (nm): 1.5 1.0 0.5 0.0 -0.5
Time (s): 100 200 300 400
BD55-1205 + NJ-ins372T RBD, $K_D$ = 341.0 ± 12.3 nM, $R^2$ = 0.96
Response (nm): 1.5 1.0 0.5 0.0 -0.5
Time (s): 100 200 300 400
BD55-1205 + NJ RBD, $K_D$ = 364.3 ± 22.1 nM, $R^2$ = 0.94
Response (nm): 1.5 1.0 0.5 0.0 -0.5
Time (s): 100 200 300 400
Acovimab + SARS-CoV-2 WT RBD, $K_D$ = 0.35 ± 0.03 nM, $R^2$ = 0.99
Response (nm): 0.5 0.4 0.3 0.2 0.1 0.0 -0.1
Time (s): 100 200 300 400
Acovimab + SARS-CoV-2 WT-A372T RBD, $K_D$ = 0.42 ± 0.03 nM, $R^2$ = 0.99
Response (nm): 0.5 0.4 0.3 0.2 0.1 0.0 -0.1
Time (s): 100 200 300 400
Acovimab + SARS-CoV-2 WT-A372del RBD, $K_D$ = 0.41 ± 0.02 nM, $R^2$ = 0.99
Response (nm): 0.5 0.4 0.3 0.2 0.1 0.0 -0.1
Time (s): 100 200 300 400
Acovimab + NJ-ins372A RBD, $K_D$ = 21.85 ± 0.09 nM, $R^2$ = 0.99
Response (nm): 0.5 0.4 0.3 0.2 0.1 0.0 -0.1
Time (s): 100 200 300 400
Acovimab + NJ-ins372T RBD, $K_D$ = 20.99 ± 0.08 nM, $R^2$ = 0.99
Response (nm): 0.5 0.4 0.3 0.2 0.1 0.0 -0.1
Time (s): 100 200 300 400
Acovimab + NJ RBD, $K_D$ = 15.79 ± 0.11 nM, $R^2$ = 0.99
Response (nm): 0.5 0.4 0.3 0.2 0.1 0.0 -0.1
Time (s): 100 200 300 400
LY-CoV1404 + SARS-CoV-2 WT RBD, $K_D$ = 1.06 ± 0.05 nM, $R^2$ = 0.99
Response (nm): 1.0 0.8 0.6 0.4 0.2 0.0 -0.2
Time (s): 100 200 300 400
LY-CoV1404 + SARS-CoV-2 WT-A372T RBD, $K_D$ = 0.77 ± 0.05 nM, $R^2$ = 0.99
Response (nm): 1.0 0.8 0.6 0.4 0.2 0.0 -0.2
Time (s): 100 200 300 400
LY-CoV1404 + SARS-CoV-2 WT-A372del RBD, $K_D$ = 0.87 ± 0.04 nM, $R^2$ = 0.99
Response (nm): 1.0 0.8 0.6 0.4 0.2 0.0 -0.2
Time (s): 100 200 300 400
LY-CoV1404 + NJ-ins372A RBD, no binding
Response (nm): 1.0 0.8 0.6 0.4 0.2 0.0 -0.2
Time (s): 100 200 300 400
LY-CoV1404 + NJ-ins372T RBD, no binding
Response (nm): 1.0 0.8 0.6 0.4 0.2 0.0 -0.2
Time (s): 100 200 300 400
LY-CoV1404 + NJ RBD, no binding
Response (nm): 1.0 0.8 0.6 0.4 0.2 0.0 -0.2
Time (s): 100 200 300 400
M22-92 + SARS-CoV-2 WT RBD, $K_D$ = 0.27 ± 0.04 nM, $R^2$ = 0.99
Response (nm): 0.8 0.6 0.4 0.2 0.0 -0.2
Time (s): 100 200 300 400
M22-92 + SARS-CoV-2 WT-A372T RBD, $K_D$ = 0.25 ± 0.08 nM, $R^2$ = 0.99
Response (nm): 0.8 0.6 0.4 0.2 0.0 -0.2
Time (s): 100 200 300 400
M22-92 + SARS-CoV-2 WT-A372del RBD, $K_D$ = 0.26 ± 0.06 nM, $R^2$ = 0.99
Response (nm): 0.8 0.6 0.4 0.2 0.0 -0.2
Time (s): 100 200 300 400
M22-92 + NJ-ins372A RBD, $K_D$ = 1.94 ± 0.18 nM, $R^2$ = 0.96
Response (nm): 0.6 0.4 0.2 0.0 -0.2
Time (s): 100 200 300 400
M22-92 + NJ-ins372T RBD, $K_D$ = 2.77 ± 0.13 nM, $R^2$ = 0.99
Response (nm): 0.6 0.4 0.2 0.0 -0.2
Time (s): 100 200 300 400
M22-92 + NJ RBD, $K_D$ = 3.13 ± 0.11 nM, $R^2$ = 0.99
Response (nm): 0.8 0.6 0.4 0.2 0.0 -0.2
Time (s): 100 200 300 400
CC25.4 + SARS-CoV-2 WT RBD, $K_D$ = 0.60 ± 0.04 nM, $R^2$ = 0.99
Response (nm): 1.0 0.8 0.6 0.4 0.2 0.0 -0.2
Time (s): 100 200 300 400
CC25.4 + SARS-CoV-2 WT-A372T RBD, $K_D$ = 0.68 ± 0.06 nM, $R^2$ = 0.99
Response (nm): 1.0 0.8 0.6 0.4 0.2 0.0 -0.2
Time (s): 100 200 300 400
CC25.4 + SARS-CoV-2 WT-A372del RBD, $K_D$ = 0.60 ± 0.05 nM, $R^2$ = 0.99
Response (nm): 1.0 0.8 0.6 0.4 0.2 0.0 -0.2
Time (s): 100 200 300 400
CC25.4 + NJ-ins372A RBD, $K_D$ = 5.85 ± 0.07 nM, $R^2$ = 0.99
Response (nm): 1.0 0.8 0.6 0.4 0.2 0.0 -0.2
Time (s): 100 200 300 400
CC25.4 + NJ-ins372T RBD, $K_D$ = 6.36 ± 0.07 nM, $R^2$ = 0.99
Response (nm): 1.0 0.8 0.6 0.4 0.2 0.0 -0.2
Time (s): 100 200 300 400
CC25.4 + NJ RBD, $K_D$ = 6.12 ± 0.06 nM, $R^2$ = 0.99
Response (nm): 1.0 0.8 0.6 0.4 0.2 0.0 -0.2
Time (s): 100 200 300 400
S309 + SARS-CoV-2 WT RBD, $K_D$ = 1.25 ± 0.09 nM, $R^2$ = 0.99
Response (nm): 0.8 0.6 0.4 0.2 0.0 -0.2
Time (s): 100 200 300 400
S309 + SARS-CoV-2 WT-A372T RBD, $K_D$ = 1.09 ± 0.09 nM, $R^2$ = 0.99
Response (nm): 0.8 0.6 0.4 0.2 0.0 -0.2
Time (s): 100 200 300 400
S309 + SARS-CoV-2 WT-A372del RBD, $K_D$ = 1.06 ± 0.12 nM, $R^2$ = 0.99
Response (nm): 0.8 0.6 0.4 0.2 0.0 -0.2
Time (s): 100 200 300 400
S309 + NJ-ins372A RBD, $K_D$ = 1.89 ± 0.22 nM, $R^2$ = 0.99
Response (nm): 0.8 0.6 0.4 0.2 0.0 -0.2
Time (s): 100 200 300 400
S309 + NJ-ins372T RBD, $K_D$ = 11.00 ± 0.22 nM, $R^2$ = 0.99
Response (nm): 0.8 0.6 0.4 0.2 0.0 -0.2
Time (s): 100 200 300 400
S309 + NJ RBD, $K_D$ = 24.62 ± 0.52 nM, $R^2$ = 0.99
Response (nm): 0.8 0.6 0.4 0.2 0.0 -0.2
Time (s): 100 200 300 400
SARS-CoV-2 WT RBD + hACE2, $K_D$ = 13.7 nM
RU: 1000 800 600 400 200 0 -200
Time (s): 100 200 300 400
SARS-CoV-2 WT-A372T RBD + hACE2, $K_D$ = 16.7 nM
RU: 1000 800 600 400 200 0 -200
Time (s): 100 200 300 400
SARS-CoV-2 WT-A372del RBD + hACE2, $K_D$ = 11.4 nM
RU: 1000 800 600 400 200 0 -200
Time (s): 100 200 300 400
NJ-ins372A RBD + hACE2, $K_D$ = 1.52 nM
RU: 1000 800 600 400 200 0 -200
Time (s): 100 200 300 400
NJ-ins372T RBD + hACE2, $K_D$ = 1.18 nM
RU: 1000 800 600 400 200 0 -200
Time (s): 100 200 300 400
NJ RBD + hACE2, $K_D$ = 1.24 nM
RU: 1000 800 600 400 200 0 -200
Time (s): 100 200 300 400

**Supplementary Fig. 11. Binding kinetics of various RBD variants with neutralizing antibodies and the hACE2 receptor.** The Y-axis represents the response. Red lines represent the response curve, and blue lines represent a 1:1 binding model. Binding affinity is expressed as the nanomolar dissociation constant ($K_D$).

Top panels: Binding kinetics for various RBDs to six antibodies measured by biolayer interferometry (BLI). Binding kinetics were measured for RBD concentrations (3.7, 11.1, 33.3, 100, and 300 nM).

Lower panel: Biacore diagrams representing the binding of each RBD to hACE2. Binding kinetics were measured for hACE2 concentrations (0, 3.7, 11.1, 33.3, 100, and 300 nM).

### Supplementary Table 1. Cryo-EM data collection, processing, and model building statistics.

| Sample | SARS-CoV-2 WT-A372T Spike HexaPro | SARS-CoV-2 WT-A372del Spike HexaPro | | | SARS-CoV-2 WT-A372T Spike HexaPro + hACE2 | | | SARS-CoV-2 WT-A372del Spike HexaPro + hACE2 | | | | SARS-CoV-2 WT-A372T Spike HexaPro + CV38-142 | |
|---|---|---|---|---|---|---|---|---|---|---|---|---|---|
| **Map** | All RBD Down | Flexible | All RBD Down (state1) | All RBD Down (state2) | Global refine S with three hACE2 (state1) | Global refine S with three hACE2 (state2) | Local refine RBD+hACE2 | Global refine S with three hACE2 (state1) | Global refine S with three hACE2 (state2) | Global refine S with two hACE2 | Local refine RBD+hACE2 | Global refine S with CV38-142 | Local refine RBD+ CV38-142 |
| **EMDB** | EMD-90385 | EMD-90386 | EMD-90387 | EMD-90388 | EMD-90389 | EMD-90390 | EMD-90391 | EMD-90392 | EMD-90393 | EMD-90394 | EMD-90395 | EMD-90396 | EMD-90397 |
| **PDB** | 40RA | - | - | 40RB | - | - | 40RC | - | - | - | 40RD | - | 40RE |
| **Data collection & processing** | | | | | | | | | | | | | |
| **Microscope/ Detector** | Glacios/Falcon4 | | | | | | | | | | | | |
| **Voltage (kV)** | 200 | | | | | | | | | | | | |
| **Magnification** | 190,000 | | | | | | | | | | | | |
| **Recording mode** | Counting | | | | | | | | | | | | |
| **Pixel size (Å)** | 0.718 | | | | | | | | | | | | |
| **Total dose (e-/Å$^2$)** | 45 | | | | | | | | | | | | |
| **Defocus range (μm)** | -0.8 to -1.8 | | | | | | | | | | | | |
| **No. of movie micrographs** | 3,450 | 4,392 | | | 3,409 | | | 4,115 | | | | 6,860 | |
| **No. of molecular projection images in map** | 135,919 | 118,942 | 178,188 | 156,405 | 102,534 | 65,931 | 168,465 | 227,978 | 69,730 | 147,116 | 444,824 | 113,222 | 113,222 |
| **Symmetry** | C3 | C1 | C3 | C3 | C1 | C1 | C1 | C1 | C1 | C1 | C1 | C1 | C1 |
| **Map pixel size (Å)** | 0.718 | | | | | | | | | | | | |
| **Map resolution (FSC 0.143; Å)** | 2.91 | 2.96 | 2.82 | 2.66 | 2.91 | 3.02 | 3.03 | 2.85 | 3.11 | 2.88 | 2.94 | 3.00 | 3.40 |
| **Map sharpening B-factor (Å$^2$)** | -92.0 | -70.1 | -96.2 | -83.8 | -63.5 | -51.8 | -87.5 | -77.1 | -54.3 | -73.7 | -100.2 | -63.1 | -90.2 |
| **Structure building and validation** | | | | | | | | | | | | | |
| **Model composition** | | | | | | | | | | | | | |
| **Non-hydrogen atoms** | 26,697 | | | 26,676 | | | 6,671 | | | | 6,725 | | 3,380 |
| **Protein residues** | 3,270 | | | 3,267 | | | 791 | | | | 790 | | 428 |
| **Ligands** | NAG:81 | | | NAG:81 | | | NAG:14/BMA:4/MAN:2/ZN:1 | | | | NAG:16/BMA:5/MAN:4/ZN:1 | | NAG:2/FUC:1 |
| **RMSD bond length (Å)/angles (°)** | 0.009/1.183 | | | 0.009/1.200 | | | 0.013/1.352 | | | | 0.014/1.390 | | 0.009/1.130 |
| **MolProbity score** | 0.92 | | | 0.73 | | | 0.79 | | | | 0.88 | | 0.59 |
| **Clash score** | 0.93 | | | 0.72 | | | 0.92 | | | | 1.38 | | 0.15 |
| **Ramachandran outliers/allowed/favored (%)** | 0/2.75/97.25 | | | 0/2.01/97.99 | | | 0/2.03/97.97 | | | | 0/2.04/97.96 | | 0/2.13/97.87 |
| **Rotamer outliers (%)** | 0 | | | 0 | | | 0 | | | | 0 | | 0 |
| **Cβ outliers (%)** | 0 | | | 0 | | | 0 | | | | 0 | | 0 |
| **d FSC model (0.5; Å)** | 3.0 | | | 2.9 | | | 3.2 | | | | 3.1 | | 3.5 |

| Sample | SARS-CoV-2 WT-A372del Spike HexaPro + CV38-142 | | RaTG13 WT Spike HexaPro | RaTG13 WT-T372A Spike HexaPro | RaTG13 WT-T372del Spike HexaPro | Pangolin_GD WT Spike HexaPro | Pangolin_GD WT-T372A Spike HexaPro | Pangolin_GD WT-T372del Spike HexaPro | | Pangolin_GD WT-T372A Spike HexaPro + hACE2 | | Pangolin_GD WT-T372del Spike HexaPro + hACE2 | |
|---|---|---|---|---|---|---|---|---|---|---|---|---|---|
| **Map** | Global refine S with CV38-142 | Local refine RBD+CV38-142 | All RBD Down | All RBD Down | All RBD Down | All RBD Down | All RBD Down | All RBD Down | Flexible | Global refine S with two hACE2 | Local refine RBD+hACE2 | Global refine S with two hACE2 | Local refine RBD+hACE2 |
| **EMDB** | EMD-90398 | EMD-90399 | EMD-90400 | EMD-90401 | EMD-90402 | EMD-90403 | EMD-90404 | EMD-90405 | EMD-90406 | EMD-90407 | EMD-90408 | EMD-90409 | EMD-90410 |
| **PDB** | - | 40RF | 40RG | 40RH | 40RI | 40RJ | 40RK | 40RL | - | - | 40RM | - | 40RN |
| **Data collection & processing** | | | | | | | | | | | | | |
| **Microscope/ Detector** | Glacios/Falcon4 | | | | | | | | | | | | |
| **Voltage (kV)** | 200 | | | | | | | | | | | | |
| **Magnification** | 190,000 | | | | | | | | | | | | |
| **Recording mode** | Counting | | | | | | | | | | | | |
| **Pixel size (Å)** | 0.718 | | | | | | | | | | | | |
| **Total dose (e-/Å$^2$)** | 45 | | | | | | | | | | | | |
| **Defocus range (µm)** | -0.8 to -1.8 | | | | | | | | | | | | |
| **No. of movie micrographs** | 5,323 | | 4,109 | 5,773 | 6,714 | 3,810 | 4,264 | 6,470 | | 11,907 | | 10,732 | |
| **No. of molecular projection images in map** | 149,052 | 149,052 | 423,142 | 588,765 | 240,835 | 214,018 | 586,819 | 400,629 | 116,203 | 103,550 | 195,524 | 151,480 | 308,190 |
| **Symmetry** | C1 | C1 | C3 | C3 | C3 | C3 | C3 | C3 | C1 | C1 | C1 | C1 | C1 |
| **Map pixel size (Å)** | 0.718 | | | | | | | | | | | | |
| **Map resolution (FSC 0.143; Å)** | 2.87 | 3.23 | 2.27 | 2.27 | 2.36 | 2.36 | 2.28 | 2.39 | 2.94 | 3.04 | 3.21 | 2.84 | 3.41 |
| **Map sharpening B-factor (Å$^2$)** | -66.2 | -85.9 | -74.0 | -78.8 | -73.5 | -72.7 | -79.1 | -84.7 | -65.0 | -59.0 | -55.4 | -67.8 | -61.5 |
| **Structure building and validation** | | | | | | | | | | | | | |
| **Model composition** | | | | | | | | | | | | | |
| **Non-hydrogen atoms** | | 3,363 | 26,331 | 26,241 | 26,268 | 25,212 | 25,080 | 25,266 | | | 6,616 | | 6,639 |
| **Protein residues** | | 427 | 3,288 | 3,288 | 3,285 | 3,135 | 3,135 | 3,138 | | | 791 | | 790 |
| **Ligands** | | NAG:2 | NAG:51 | NAG:45 | NAG:48 | NAG:54 | NAG:45 | NAG:54/BMA:3 | | | NAG:12/BMA:2/MAN:2/ZN:1 | | NAG:14/BMA:4/ZN:1 |
| **RMSD bond length (Å)/angles (°)** | | 0.009/1.139 | 0.010/1.232 | 0.009/1.238 | 0.009/1.265 | 0.009/1.161 | 0.008/1.107 | 0.010/1.216 | | | 0.010/1.247 | | 0.010/1.368 |
| **MolProbity score** | | 0.84 | 0.75 | 1.03 | 0.93 | 0.80 | 0.81 | 0.74 | | | 0.68 | | 0.80 |
| **Clash score** | | 1.06 | 0.35 | 1.35 | 0.98 | 1.03 | 1.05 | 0.74 | | | 0.54 | | 1.01 |
| **Ramachandran outliers/allowed/favored (%)** | | 0/2.14/97.86 | 0/2.67/97.33 | 0/2.94/97.06 | 0/2.76/97.24 | 0/1.86/98.14 | 0/1.86/98.14 | 0/1.86/98.14 | | | 0/1.91/98.09 | | 0/1.15/98.85 |
| **Rotamer outliers (%)** | | 0 | 0 | 0 | 0 | 0 | 0 | 0 | | | 0 | | 0 |
| **Cβ outliers (%)** | | 0 | 0 | 0.1 | 0 | 0 | 0 | 0 | | | 0 | | 0.13 |
| **d FSC model (0.5; Å)** | | 3.4 | 2.3 | 2.3 | 2.5 | 2.5 | 2.3 | 2.5 | | | 3.4 | | 3.6 |

| Sample | WIV1 WT Spike HexaPro | WIV1 WT-T372A Spike HexaPro | | WIV1 WT-T372del Spike HexaPro | | WIV1 WT Spike HexaPro + hACE2 | | WIV1 WT-T372A Spike HexaPro + hACE2 | | WIV1 WT-T372del Spike HexaPro + hACE2 | |
|---|---|---|---|---|---|---|---|---|---|---|---|
| **Map** | All RBD Down | All RBD Down | Flexible | Flexible (state1) | Flexible (state2) | Global refine S with two hACE2 | Local refine RBD+hACE2 | Global refine S with hACE2 | Local refine RBD+hACE2 | Global refine S with two hACE2 | Local refine RBD+hACE2 |
| **EMDB** | EMD-90411 | EMD-90412 | EMD-90413 | EMD-90414 | EMD-90415 | EMD-90421 | EMD-90416 | EMD-90417 | EMD-90418 | EMD-90419 | EMD-90420 |
| **PDB** | 40RO | 40RP | - | - | - | - | 40RQ | - | 40RR | - | 40RS |
| **Data collection & processing** | | | | | | | | | | | |
| **Microscope/ Detector** | Glacios/Falcon4 | | | | | | | | | | |
| **Voltage (kV)** | 200 | | | | | | | | | | |
| **Magnification** | 190,000 | | | | | | | | | | |
| **Recording mode** | Counting | | | | | | | | | | |
| **Pixel size (Å)** | 0.718 | | | | | | | | | | |
| **Total dose (e-/Å$^2$)** | 45 | | | | | | | | | | |
| **Defocus range (µm)** | -0.8 to -1.8 | | | | | | | | | | |
| **No. of movie micrographs** | 6,220 | 6,674 | | 8,739 | | 10,782 | | 10,206 | | 11,447 | |
| **No. of molecular projection images in map** | 772,887 | 409,774 | 151,136 | 490,522 | 364,108 | 118,065 | 118,065 | 171,656 | 171,656 | 148,511 | 148,511 |
| **Symmetry** | C3 | C3 | C1 | C1 | C1 | C1 | C1 | C1 | C1 | C1 | C1 |
| **Map pixel size (Å)** | 0.718 | | | | | | | | | | |
| **Map resolution (FSC 0.143; Å)** | 2.25 | 2.44 | 2.83 | 3.11 | 3.13 | 3.32 | 3.82 | 3.19 | 3.33 | 3.23 | 3.20 |
| **Map sharpening B-factor (Å$^2$)** | -77.0 | -85.2 | -72.2 | -108.0 | -103.0 | -77.3 | -106.3 | -81.9 | -88.0 | -81.5 | -94.0 |
| **Structure building and validation** | | | | | | | | | | | |
| **Model composition** | | | | | | | | | | | |
| **Non-hydrogen atoms** | 26,220 | 26,172 | | | | | 6,575 | | 6,559 | | 6,568 |
| **Protein residues** | 3,255 | 3,255 | | | | | 791 | | 791 | | 790 |
| **Ligands** | NAG:54/EIC:3 | NAG:51/EIC:3 | | | | | NAG:10/BMA:1/MAN:1/ZN:1 | | NAG:9/BMA:1/MAN:1/ZN:1 | | NAG:10/BMA:1/MAN:1/ZN:1 |
| **RMSD bond length (Å)/angles (°)** | 0.008/1.107 | 0.009/1.155 | | | | | 0.010/1.360 | | 0.009/1.208 | | 0.008/1.241 |
| **MolProbity score** | 0.85 | 0.83 | | | | | 0.96 | | 0.78 | | 0.69 |
| **Clash score** | 0.74 | 0.58 | | | | | 1.56 | | 0.78 | | 0.55 |
| **Ramachandran outliers/allowed/favored (%)** | 0/2.59/97.41 | 0/2.69/97.31 | | | | | 0/2.29/97.71 | | 0.13/1.02/98.86 | | 0/1.40/98.60 |
| **Rotamer outliers (%)** | 0 | 0 | | | | | 0 | | 0 | | 0 |
| **Cβ outliers (%)** | 0.1 | 0.1 | | | | | 0.13 | | 0.4 | | 0 |
| **d FSC model (0.5; Å)** | 2.3 | 2.6 | | | | | 4.2 | | 3.5 | | 3.3 |

#### Supplementary Table 2. Cryo-EM particle distribution of apo sarbecovirus spikes.

| Cryo-EM particle distribution (Apo spikes) | | |
| --- | --- | --- |
| | All RBD Down % | Flexible % |
| SARS-CoV-2 WT A372T | 100 | 0 |
| SARS-CoV-2 WT | 61 | 39 |
| SARS-CoV-2 WT A372del | 74 | 26 |
| RaTG13 WT | 100 | 0 |
| RaTG13 T372A | 100 | 0 |
| RaTG13 T372del | 100 | 0 |
| Pangolin_GD WT | 100 | 0 |
| Pangolin_GD T372A | 100 | 0 |
| Pangolin_GD T372del | 89 | 11 |
| WIV1 WT | 100 | 0 |
| WIV1 T372A | 73 | 27 |
| WIV1 T372del | 0 | 100 |

#### Supplementary Table 3. Cryo-EM particle distribution of hACE2-bound sarbecovirus spikes.

| Cryo-EM particle distribution (ACE2-bound spikes) | | |
| --- | --- | --- |
| | All RBD Down % | At least one RBD up % |
| SARS-CoV-2 WT A372T + hACE2 | 58 | 42 |
| SARS-CoV-2 WT + hACE2 | 33 | 67 |
| SARS-CoV-2 WT A372del + hACE2 | 0 | 100 |
| Pangolin_GD WT + hACE2 | 100 | 0 |
| Pangolin_GD T372A + hACE2 | 92 | 8 |
| Pangolin_GD T372del + hACE2 | 85 | 15 |
| WIV1 WT + hACE2 | 70 | 30 |
| WIV1 T372A + hACE2 | 53 | 47 |
| WIV1 T372del + hACE2 | 0 | 100 |
